# Phase Separation of Two Highly Charged Disordered Proteins Resolved at the Residue Level

**DOI:** 10.64898/2026.12.07.771924

**Authors:** Freia S. Buus, Miloš T. Ivanović, Andreas Prestel, Nicola Galvanetto, Stefan Stürup, Robert B. Best, Benjamin Schuler, Birthe B. Kragelund

## Abstract

Biomolecular condensate formation can be driven by various interactions, including electrostatics. A prominent example of such a charge-driven complex coacervate is that formed by the linker histone H1.0 and its chaperone prothymosin α - two oppositely, highly charged and disordered proteins. Despite high macroscopic viscosity of the condensate, the constituent proteins remain extremely dynamic at the molecular scale (Galvanetto *et al*., 2023, Galvanetto *et al*., 2025). Here, we use nuclear magnetic resonance (NMR) spectroscopy to obtain residue-specific information of interactions, local structure and backbone dynamics of the proteins in their coexisting dilute and dense phases. By exploiting pronounced differences in translational diffusivity between the dilute and dense phases, we selectively probe proteins within the dense phase in a biphasic sample. We observe that proteins in the dense phase interact across more extensive regions than those in the dilute phase, resulting in slowed backbone dynamics. All-atom molecular dynamics simulations are in good overall agreement with the NMR data, providing a stringent benchmark of the force field at a residue-resolved level. In addition, inductively coupled plasma mass spectrometry reveals the presence of protein-associated counterions and differential ion partitioning between the coexisting phases, with the former influencing ionic strength and thus phase populations. Together, the results bridge residue-level structure and dynamics with chain behaviour and previously characterized molecular and mesoscale condensate properties, additionally revealing how condensate formation impacts the ionic environment. Combining these complementary methods provides a multiscale understanding of the highly dynamic condensate and reveals properties that may support efficient biological reactions.

**Significance Statement:** Biomolecular condensates are increasingly recognised for their abundance and functional roles in cells. Determining the structural and dynamic properties of proteins within condensates and how condensate formation shapes the environment is essential for understanding their biological implications. Here we combine NMR and all-atom MD simulations to study the residue-level structure and dynamics of a condensate formed by two charged and disordered human proteins, along with ICP-MS to determine how condensate formation affects ion distribution. Despite the high protein concentrations and their decreased translational diffusion in the dense phase, the proteins retain structural disorder with moderately reduced backbone dynamics originating from an increased number of chain contacts. Condensate formation affects the ionic environment through differential ion partitioning between the phases.

## Introduction

Biomolecular condensates are membraneless molecular assemblies typically composed of proteins and/or nucleic acids that form through phase separation^1–3^. In cells, these condensates have been associated with crucial biological roles in diverse processes such as gene expression, DNA repair, signal transduction, and chromatin organization^4–8^, and their dysregulation has been implicated in diseases including cancer and neurodegenerative disorders^9,10^. A key factor enabling macromolecules to undergo phase separation is multivalency. Intrinsically disordered proteins (IDPs), as well as proteins containing long intrinsically disordered regions (IDRs), which lack stable three-dimensional structures, are particularly prone to engaging in multivalent interactions, rendering them abundant in biomolecular condensates^1,11,12^. This multivalency can provide a dynamic interchain network mediated by weak interactions including hydrophobic, electrostatic, cation-π, and π-π interactions^13,14^. Among these, electrostatic interactions play an especially prominent role in driving phase separation of proteins with high net charge or pronounced charge patterning^15^. In many respects, these charge-driven condensates can be interpreted within the framework of complex coacervation of polyelectrolytes, a concept originating in polymer physics, describing the demixing of oppositely charged polyelectrolytes into a polymer-rich dense phase coexisting with a polymer-depleted dilute phase^16,17^. This demixing process can be accompanied by counterion release and differential ion partioning^18^. Although complex coacervation has long been studied in polymer science, its relevance to biological systems composed of highly charged IDPs and nucleic acids has just recently been recognized^19–21^.

Here, we study an example of a charge-driven condensate formed by two highly and oppositely charged intrinsically disordered human proteins: The linker histone H1.0 (H1, net charge +53) and its nuclear chaperone prothymosin α (ProTα, net charge -43). Both proteins are involved in chromatin condensation and remodelling: H1 plays a role in chromatin condensation through nucleosome binding^7,22,23^, while ProTα remodels chromatin by binding H1, promoting the dissociation of H1 from nucleosomes and increasing its mobility within the nucleus^24–26^. ProTα and H1 have been shown to form a high-affinity complex while retaining structural disorder^27^. The highly disordered nature of ProTα is preserved even upon interaction with the isolated globular domain (GD) of H1, an interaction that is driven by the net charge and dependent on the charge clustering of the GD^28^. A recent study using single-molecule Förster energy transfer (smFRET) and all-atom molecular dynamics (MD) simulations has shown that at high protein concentrations, and favoured by low ionic strength, H1 and ProTα undergo phase separation into a dilute phase, dominated by a highly dynamic and disordered heterodimer, and a dense phase, which is viscous and protein-enriched^21^. Despite the high macroscopic viscosity, both IDPs retain rapid dynamics within the dense phase, a behaviour that was attributed to the short lifetimes of intermolecular residue-residue interactions in the nanosecond range^21,29^. However, direct experimental insights into residue-specific dynamics have remained limited.

Here, we use NMR spectroscopy to probe residue-specific backbone dynamics and local structure of ProTα and H1 in their monomeric states, as well as in the dilute and dense phases. We find that both IDPs retain their disordered nature across all these assembly states. In the dense phase, changes in backbone dynamics extend beyond the most acidic regions interacting in the heterodimer to include additional segments of the ProTα chain with lower charge density^27^. In addition, we analysed whether phase separation is accompanied by counterions and differential ion partitioning. By determining Na^+^ and K^+^ concentrations using inductively coupled plasma mass spectrometry (ICP-MS), we show that Na^+^ concentration scales with protein concentration, consistent with Na^+^ acting as a counterion carried over with purified ProTα. Furthermore, condensate formation is accompanied by differential ion partitioning, with higher K^+^ concentrations observed in the dilute phase than in the dense phase. Our findings have broader implications for understanding how charge-driven interactions in IDPs shape both molecular dynamics and the ionic environment within and around biomolecular condensates.

## Results

### ProTα and H1 remain disordered in both dense and dilute phases

To quantify the properties of the dense phase of the ProTα:H1 condensate at the residue level, we used NMR spectroscopy. All experiments were performed under conditions that favour the formation of the dense phase, keeping ProTα and H1 at a charge-balanced molar ratio of 1.2:1 and at sufficiently low ionic strength (TEK buffer with 25 mM KCl)^21^ (Fig. S1A). Under these conditions, mixing ProTα and H1 reproducibly results in droplet formation^21^ (Fig. 1A). Analogously, as the C-terminal domain of H1 (H1-CTD) is the main driver of the interaction with ProTα^27^, mixing ProTα and H1-CTD at a charge balanced molar ratio of 1:1.05, also reproducibly resulted in droplet formation (Fig. S1B). To obtain residue-specific information, ^1^H-^15^N heteronuclear single quantum coherence (HSQC) spectra were recorded on ^15^N-ProTα and H1 for both a dilute-phase sample, isolated from the supernatant of a centrifuged biphasic sample, and for a biphasic sample in which the droplets were sedimented to form a continuous dense phase at the bottom of the NMR tube. In the biphasic sample, the NMR coil volume encompassed both the dense and dilute phases, enabling their simultaneous measurement (Fig. S2A). The resulting spectrum revealed two sets of peaks: one set of sharp, well-resolved peaks and a second set of very broad and inhomogeneous peaks. The sharp peaks overlaid with those observed in the isolated dilute-phase spectrum (Fig. S2B), indicating they originate from proteins in the dilute phase. Thus, the broad peaks could be attributed to proteins residing in the dense phase. The poor spectra of the dense phase were likely influenced by either an inhomogeneity within the dense phase or by droplets interacting with the glass walls of the NMR tube, altering the magnetic susceptibility^30^.

**Figure 1.**
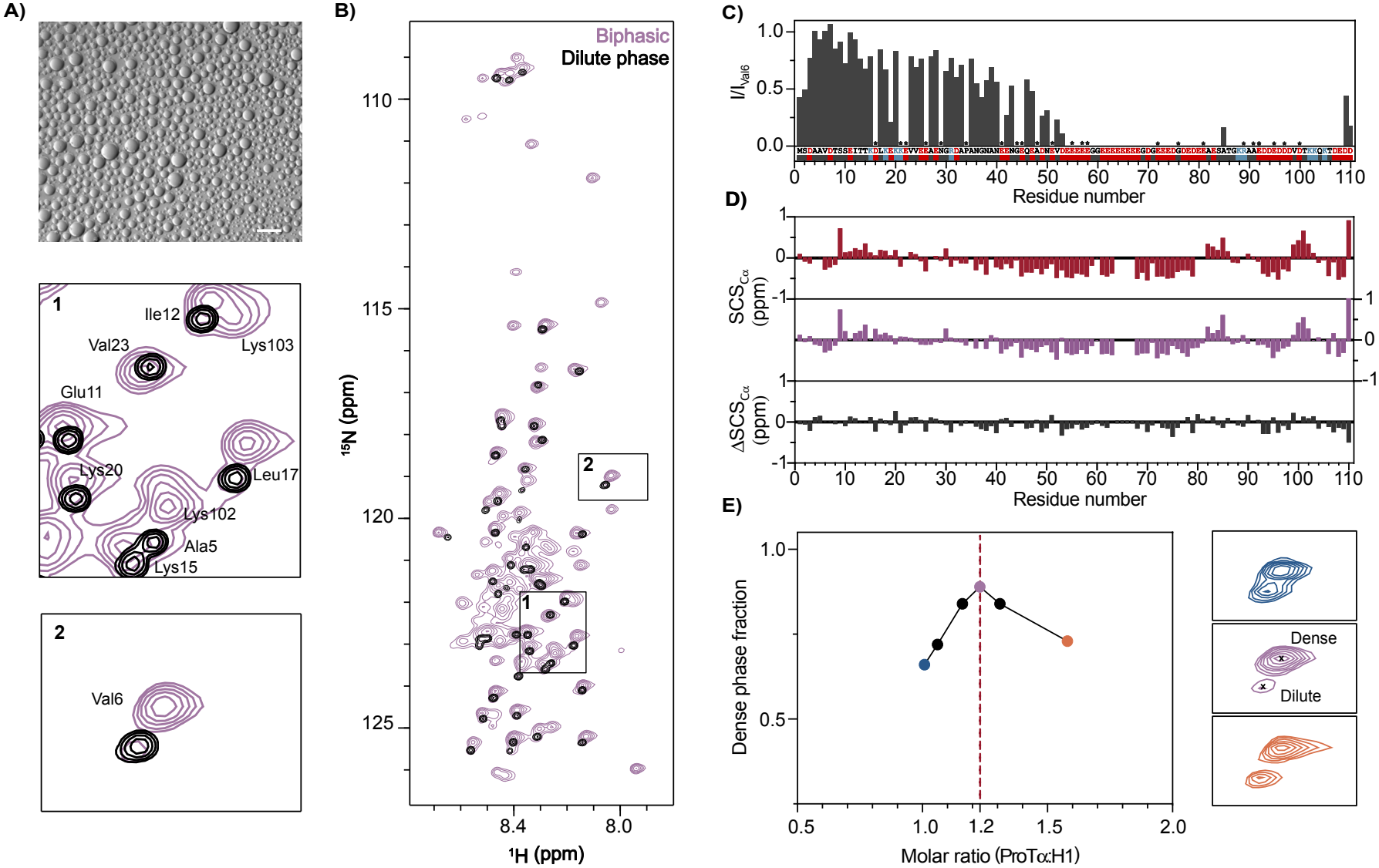
Properties of ProTα in the dilute and dense phases in phase separated ProTα:H1. **A)** Differential interference contrast (DIC) microscopy image of ProTα and H1 mixed at charge balance ratio in TEK buffer (25 mM KCl, 0.1 mM EDTA, 10 mM Tris-HCl, pH 7.4). Scalebar: 50 µm. **B)** ^1^H-^15^N HSQC spectra of a biphasic sample of 375 µM ^15^N-ProTα and 305 µM H1 (purple) prepared in TEK buffer with 25 mM KCl and 0.4% (w/v) agarose and of the corresponding dilute phase sample (black) with zoom of the marked boxes 1-2. **C)** Intensity of NMR peaks of ^15^N-ProTα:H1 in the dilute phase normalized to the intensity of the Val6 peak measured in the same spectrum. Black asterisks indicate overlapping peaks and/or insufficient data quality. **D)** Secondary Cα chemical shifts (SCS_Cα_) of ProTα alone (150 µM, red) in TEK buffer with 25 mM KCl, phase separated ProTα:H1 (375 µM: 305 µM, purple) in TEK buffer with 25 mM KCl and 0.4% (w/v) agarose and their differences (ΔSCS_Cα_, black). **E)** The fraction of dense phase NMR peak volume relative to the dilute phase NMR peak volume of Val6 as a function of the ProTα:H1 molar ratio, defined as [ProTα]/[H1]. The vertical dashed red line indicates the charge balance molar ratio. Spectral zooms on the Val6 peaks at three selected ProTα:H1 molar ratios (left); data points and spectra are colored correspondingly. Zooms for all measured ProTα:H1 ratios are shown in Fig. S4A.

Low-percentage agarose hydrogels have previously been shown to stabilize liquid droplets and prevent their interaction with the NMR tube glass wall as well as droplet fusion and sedimentation during spectral acquisition, remaining largely non-interactive with most proteins^30–32^. To test this approach, we used ^15^N-ProTα alone and in complex with H1-CTD at higher ionic strength (163 mM), where phase separation is not observed. Both the ^1^H-^15^N HSQC spectra and ^15^N spin relaxation data for ^15^N-ProTα alone and in complex with H1-CTD were indistinguishable in the absence and presence of 0.4% (w/v) agarose, indicating that the conformational ensembles and the dynamics of the proteins are not affected by the agarose hydrogel (Fig. S3). To analyse whether this approach reduces peak broadening, we incorporated 0.4% (w/v) agarose into the biphasic sample of ^15^N-ProTα and full-length H1. Under these conditions, the phase-separated droplets were captured within the agarose hydrogel (Fig. S3A). The resulting ^1^H-^15^N HSQC spectrum displayed a highly improved resolution of the dense phase, with well-defined signals (Fig. 1B). The agarose approach was therefore used to study the ProTα:H1 condensates.

The dilute phase is readily isolated from the biphasic sample by centrifugation and can be studied in isolation. In the ^1^H-^15^N HSQC spectrum of the isolated dilute phase, several peaks of ProTα exhibit markedly reduced intensity, some broadened beyond detection. The most pronounced changes occur in the region of ProTα spanning residue Gln46-Glu108, corresponding to the most acidic region of the protein (Fig. 1C). This region of ProTα has previously been identified as dominating the interaction with H1 in a dimeric complex, based on CSPs obtained at higher ionic strength (165 mM), where the region remained detectable^27^. In contrast to those experiments, the present experiments were carried out at lower ionic strength (33 mM). Under these conditions, reduced charge screening is expected to strengthen electrostatic interactions between negatively charged residues in ProTα and positively charged residues in H1, potentially increasing the lifetime of these contacts^21^. The lower ionic strength may also favour the formation of higher-order oligomers, such as trimers, with exchange between heterodimers and these oligomers potentially occurring in the intermediate exchange regime on the NMR timescale^33,34^, although contributions from other exchange processes cannot be excluded.

When comparing the ^1^H-^15^N HSQC spectra of the isolated dilute phase and the biphasic samples, the overall chemical shifts of the dilute and dense phases are highly similar, with only a few residues exhibiting distinct peaks from each phase (Fig. 1B, zoom 1). However, the signals originating from the dense phase are much stronger because of the higher concentration of protein in the droplets, which therefore dominate the biphasic spectrum. The high similarity of the ^1^H-^15^N HSQC spectra indicates that the overall ensemble properties of ProTα remain very similar upon transition from the dilute phase to the dense phase. Consistently, the secondary C_α_ chemical shifts (SCS_Cα_), which are dominated by the dense phase, confirm that ProTα remains intrinsically disordered in the dense phase without formation of secondary structures (Fig. 1D). Although most residues show substantial overlap between peaks of the dilute and dense phases in the biphasic spectrum, a small number of residues exhibit clearly distinguishable peaks in each phase. For example, Val6 shows two distinct peaks in the biphasic sample, corresponding to the dilute and dense phases, respectively (Fig. 1B, zoom 2), and this difference enables the simultaneous tracking of both phases within the same sample. Thus, populations could be assessed from estimating the volume fractions of the dense-phase peak relative to the dilute-phase peak of Val6 across varying ProTα:H1 molar ratios (Fig 1E). The dense-phase fraction varies with mixing ratio and reaches a maximum at the charge balance ratio, confirming that phase separation is most pronounced there^21^ (Fig. 1E, Fig. S4A). Intriguingly, the chemical shifts of Val6 in the dilute phase are perturbed differently depending on the ratio of ProTα and H1 (Fig. S4B). When comparing to free ProTα, increasing H1 concentrations beyond the charge balance ratio results in larger chemical shift perturbations (CSPs) of the dilute phase peak, suggesting that ProTα in the dilute phase engages in higher-order complexes with an excess of H1, such as trimers of one ProTα bound to two H1 molecules seen previously^33,34^. In contrast, when H1 is present at a concentration below charge balance, the dilute phase peak shifts closer to that of free ProTα, in keeping with the formation of higher-order complexes with an excess of ProTα, such as two ProTα bound to one H1 molecule (Fig. S4B).

### Distinct translational diffusion rates enable residue-specific analyses of the dense phase

In the case of the predominantly charge-driven complex between ProTα and H1, residue-specific analysis of the dilute and dense phase proteins is complicated by substantial spectral overlap. While the dilute phase can be isolated and studied independently, the dense phase, in the given setup, must be studied within a biphasic setting, where signals from both phases are present. However, by employing diffusion-ordered spectroscopy (DOSY) NMR, the two sets of peaks can be distinguished based on their different translational diffusion coefficients^30^. In a pseudo 3D-DOSY experiment, the peak intensities originating from protein in the dilute phase decreased and eventually disappeared with increasing gradient field strength, reflecting their rapid diffusion during the diffusion delay (Δ = 200 ms). In contrast, peaks from proteins in the dense phase remained observable even at high gradient strengths, consistent with a much slower diffusion rate. This contrast was particularly evident for the isolated Val6, where the dilute and dense phase peaks can be tracked separately (Fig. 2A, Fig. S5A-B). By fitting the intensity decay profiles with the Stejskal-Tanner equation^35^, the diffusion coefficients (*D)* of ProTα in both phases were determined (Fig. 2B). For the dilute and dense phase proteins, *D* was (75 ± 4) ·10^-12^ m^2^s^-1^ and (1.7 ± 0.3) ·10^-12^ m^2^s^-1^, respectively. For comparison, the diffusion coefficient of free ProTα, measured using a standard 1D DOSY experiment, was *D* = (83 ± 3) ·10^-12^ m^2^ s^-1^ (Fig. S5C).

**Figure 2.**
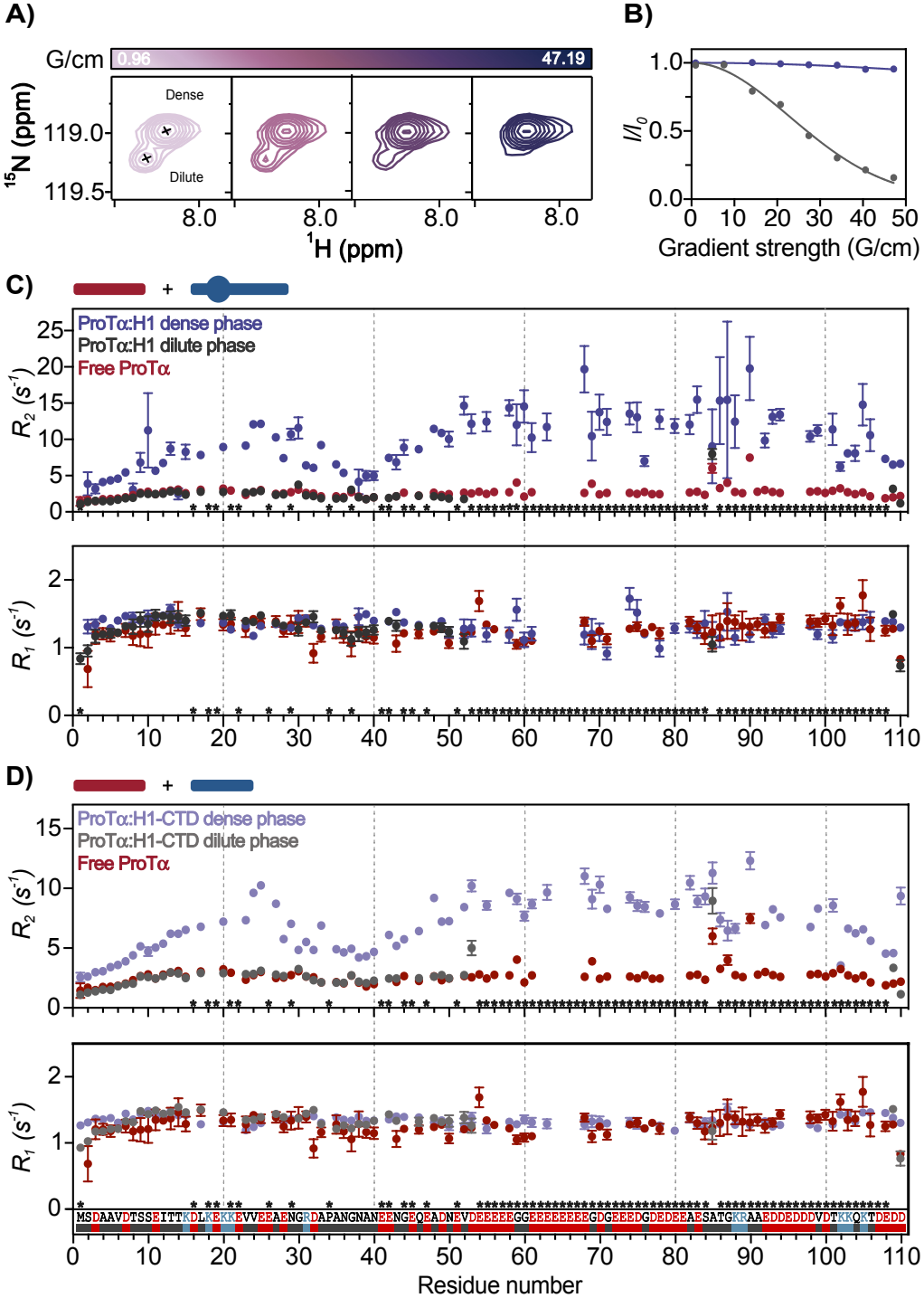
Phase separation impacts dynamics across the chain of ProTα. **A)** Zoom on DOSY spectra of Val6 (zoom-region 2 from Fig. 1B), with peaks from the dilute and dense phases annotated. Changes in DOSY spectra with increasing gradient strength displayed vertically, with gradient strength represented by a color gradient from light pink (low) to dark purple (high). Full DOSY spectra for all measured gradient strengths are shown in Fig. S5. The DOSY experiment was recorded with a diffusion delay of 200 ms and a gradient pulse length of 3 ms. **B)** Normalized peak intensity decays of Val6 dilute phase (dark grey) and dense phase (dark purple) as a function of increasing gradient strength. I is the intensity of the integrated peak at varying gradient strength and I0 the extrapolated value at zero gradient strength. **C)** R2 (top) and R1 (bottom) relaxation rates of ^15^N-ProTα in the dense phase with H1 (dark purple), in the dilute phase with H1 (dark grey), and alone (red). Pictograms representing ProTα (red) and full-length H1 (blue) are shown at the top. **D)** R2 (top) and R1 (bottom) relaxation rates of ^15^N-ProTα in the dense phase with H1-CTD (light purple), in the dilute phase with H1-CTD (light grey), and alone (red). Pictograms representing ProTα (red) and H1-CTD (blue) are shown at the top. For D)-E), data were recorded at 800 MHz on 375 µM ^15^N-ProTα with either 305 µM H1 or 394 µM H1-CTD, and on 50 µM ^15^N-ProTα alone, all in TEK buffer with 0.4% (w/v) agarose, 25 mM KCl. Error bars are standard errors of the fit to the experimental data. Black asterisks indicate prolines, unassigned residues, or overlapping peaks and/or insufficient data quality in one or more datasets.

The diffusion coefficients of ProTα were determined under the assumption that no significant protein exchange occurs between the two phases during the delay time of the DOSY NMR experiment. This assumption was supported by a ZZ-exchange experiment, revealing that no exchange peaks could be observed even at delay times up to 700 ms, supporting that proteins in the two phases does not show a pronounced exchange on this timescale (Fig. S6A). Moreover, the obtained diffusion coefficients of the dilute and dense phases are consistent with previously reported values determined using fluorescence correlation spectroscopy (FCS)^21^ (*D* = (74 ± 8) ·10^-12^ m^2^ s^-1^, and *D* = (2.7 ± 0.7) ·10^-12^ m^2^ s^-1^ for the ProTα:H1 dimer (dilute phase) and the dense phase, respectively).

In conclusion, and in line with previous data, we show using NMR that the diffusion behaviour of ProTα in the dilute and dense phases is markedly different: in the dense phase, ProTα diffuses ∼45 fold slower than in the dilute phase or as free ProTα, whereas ProTα in the dilute phase, which is dominated by a dimeric H1:ProTα complex^21^, exhibits diffusion behaviour comparable to that of free ProTα. This pronounced difference in diffusivity together with the indication of slow interphase exchange within the millisecond timescale of the DOSY NMR experiment, enables a selective study of the dense phase proteins in a biphasic sample using diffusion filtered NMR (Fig. S6B).

### Backbone dynamics of ProTα in the dense phase are affected across the length of its chain

Previous experimental descriptions of the dynamics of phase-separated ProTα:H1 have primarily been obtained at the molecular level using single-molecule fluorescence techniques^21^. By incorporating NMR spectroscopy, residue-level information can be obtained. Here we employ diffusion-filtered ^15^N spin relaxation experiments (longitudinal (*R_1_)* and transverse (*R_2_)* reporting on pico- to nanosecond timescale dynamics, in which *R_2_* is additionally sensitive to slower exchange contributions on the micro- to- millisecond timescale^36^) to selectively probe the backbone dynamics of ProTα within the dense phase. Both full-length H1 and H1-CTD were included to assess whether the observed dynamics depend on the presence of full-length H1 or whether they are primarily governed by the highly charged CTD, previously described to dominate the interaction with ProTα^27^. For a comparison at the same low ionic strength conditions needed for inducing condensation, we also acquired ^15^N spin relaxation data on free ProTα at the same conditions (33 mM total ionic strength). The *R_1_* and *R_2_* relaxation rates of free ProTα display generally low and uniform values across the sequence, consistent with rapid backbone dynamics (Fig. 2C-D). A complete comparison with the dilute phase is not feasible, as some peaks from the C-terminal acidic region of ProTα exhibit line-broadening in the dilute phase, resulting in signal loss, as discussed above (Fig. 1C). However, the observable region of ProTα in the dilute phase displays *R_1_* and *R_2_* values comparable to those of free ProTα (Fig. 2C-D). To gain insight into the dynamics of the interacting C-terminal acidic region, we examined the ProTα:H1 complex at charge balance at increased ionic strength (163 mM), conditions under which previous studies have shown the complex to be predominantly dimeric, which is also the dominant species present in the dilute phase^21,27^. Under these conditions, residues in the C-terminal acidic region of ProTα remain observable but exhibit elevated *R_2_* values relative to free ProTα (Fig. S7). A similar pattern was observed for the ProTα:H1-CTD complex a high ionic strength (163 mM) (Fig. S3E). In contrast, diffusion-filtered relaxation measurements of the dense phase revealed essentially unchanged *R_1_* values but consistently elevated *R_2_* values across most of the sequence. Comparison of ProTα in the dense phases of the two condensates, ProTα:H1 and ProTα:H1-CTD, respectively, reveals a remarkably similar pattern in *R_1_* and *R_2_* relaxation rates (Fig. 2C-D), highlighting the CTD as the main interaction region in the dense phase. On average, the *R_2_* values increased from 2.65 s^-1^ in free ProTα to 9.95 s^-1^ for ProTα in the dense phase of ProTα:H1 condensates, suggesting slower segmental and interaction-mediated dynamics, which is closely linked to the slowed chain relaxation observed in the dense phase by single-molecule FRET^21^. The *R_2_* values were generally slightly lower in the H1-CTD condensate increasing to 7.04 s^-1^ on average in the dense phase, potentially reflecting the absence of the folded globular domain present in full-length H1.

Together, these findings suggest that not only the most acidic region of ProTα, but a more widespread network of contacts contributes to its interaction with H1 in the dense phase of the condensate, in agreement with the extensive contacts observed in MD simulations^21^. However, a region spanning residue Ala33-Asn40, comprising the longest contiguous segment of uncharged residues and rich in asparagine, exhibits minimal changes in observed *R_2_* values, indicating that the backbone dynamics in this segment of ProTα remain much less affected in the dense phase.

### The C-terminal domain of H1 is fully disordered and phase separates with ProTα

Using NMR spectroscopy for residue-specific analysis of full-length H1 alone and in complex with ProTα has proven challenging due to pronounced spectral overlap of the many lysine residues and fast amide exchange due to the high positive net charge, both of which complicate backbone assignments^27^. To simplify the system, we focused on H1-CTD, which carries most of the positive charges (+41 out of +53), and serves as a suitable proxy for H1:ProTα interactions, based on the above data. To reduce amide exchange, we adjusted the pH from 7.4 to 6.0. Although this change in pH at low ionic strength may influence the charge properties of the proteins^33^, the dilute and dense phase populations remained unchanged between pH 7.4 and pH 6.0 (Fig. S8). The ^1^H-^15^N HSQC spectrum of H1-CTD displays narrow chemical shift dispersion in the ^1^H dimension, consistent with its disordered nature. The spectrum also overlaps closely with the narrowly dispersed peaks of full-length H1, supporting the structural similarity of H1-CTD both in isolation and in the context of the full-length protein (Fig. S9). The resonances of the backbone nuclei were successfully assigned, and the subsequent residue-specific analysis of SCS_Cα_ showed no evidence of persistent or transient secondary structure formation in the free H1-CTD (Fig. 3B, Fig. S10). To probe the residue-level effects from ProTα binding to H1-CTD in the dense phase, ^15^N-H1-CTD was mixed with ProTα at charge balance (molar ratio 1.05:1). The resulting biphasic sample was analysed by NMR. Comparison of the ^1^H-^15^N HSQC spectra recorded with and without a diffusion filter, thus reporting on the dense phase and on the combined dilute and dense phases, respectively, revealed no pronounced chemical shift perturbations between the two conditions, only line broadening (Fig. 3A). The absence of chemical shift perturbations between the dilute and dense phase suggests that H1-CTD experiences similar average chemical environments, potentially reflecting the formation of similar contacts in the two phases.

**Figure 3.**
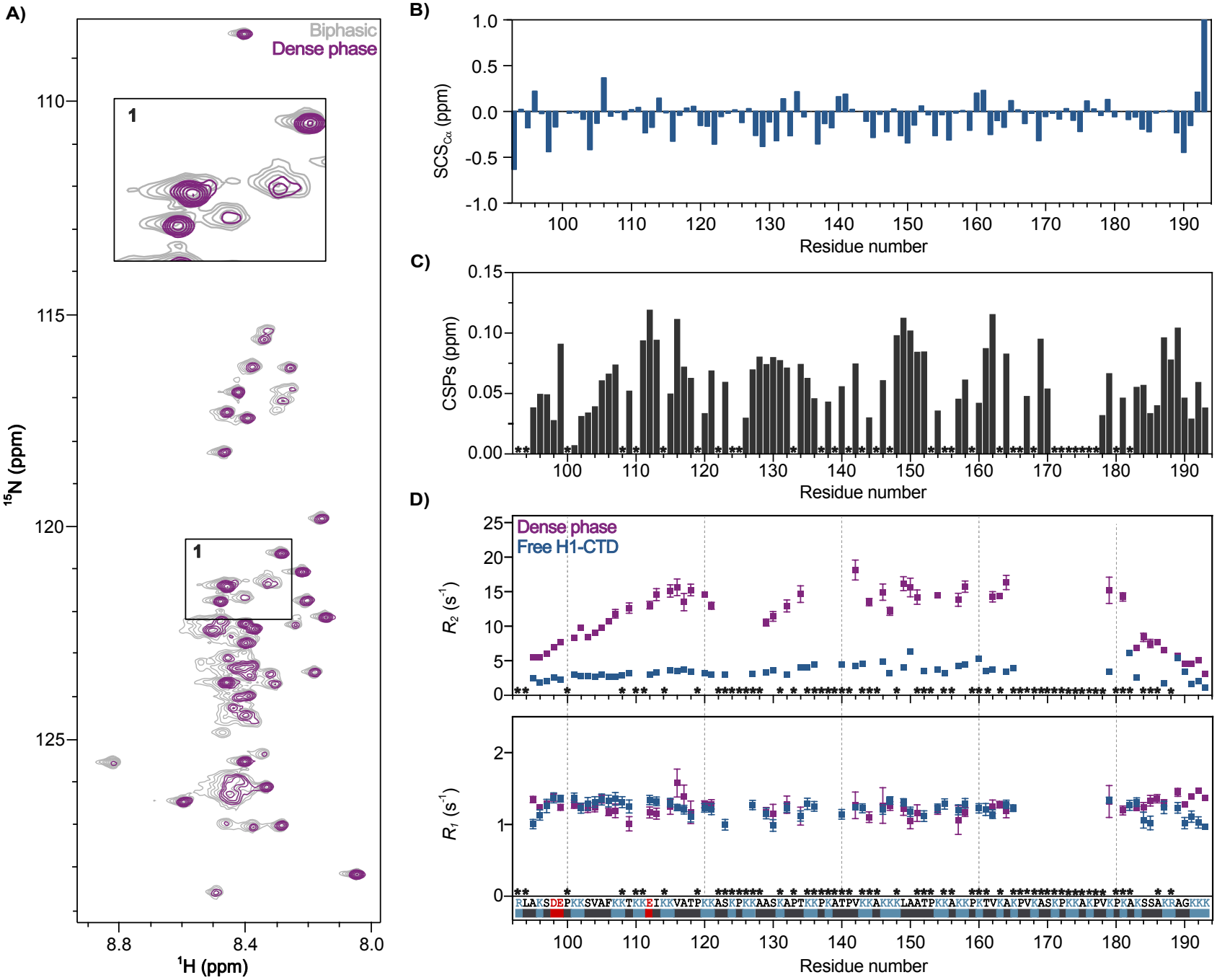
H1-CTD remains disordered with uniformly affected backbone dynamics in the dense phase. **A)** ^1^H-^15^N HSQC spectra of a biphasic sample of 221 µM ^15^N-H1-CTD and 210 µM ProTα (grey) and the corresponding dense phase spectrum acquired using a diffusion filter (purple), with a zoom of the region marked as box 1. Note that the spectra are not displayed at the same contour levels. **B)** Cα secondary chemical shifts (SCS_Cα_) of H1-CTD alone (221 µM) in TEK buffer with 155 mM KCl, pH 6. **C)** Chemical shift perturbations (CSPs) between ^15^N-H1-CTD alone (200 µM) and ^15^N-H1-CTD in the dense phase with ProTα (panel A). **D)** R2 (top) and R1 (bottom) relaxation rates of ^15^N-H1-CTD alone (blue) and of ^15^N-H1-CTD in the dense phase with ProTα (purple). Data were recorded at 800 MHz on 200 µM ^15^N-H1-CTD alone and on 221 µM ^15^N-H1-CTD with 210 µM ProTα in TEK buffer with 0.4% (w/v) agarose, 25 mM KCl, pH 6. Error bars are standard errors of the fit to the experimental data. Black asterisks indicate prolines, unassigned residues, or overlapping peaks and/or insufficient data quality in one or more datasets.

Comparing free H1-CTD and H1-CTD in the dense phase, reveals relatively uniform CSPs across the sequence of H1-CTD, indicating the absence of a localized interaction site but instead suggesting involvement of the entire chain (Fig. 3C, Fig. S11). We expect similar CSP behaviour between free H1-CTD and H1-CTD in the dilute phase, given the observed absence of chemical shift perturbations between the dilute and dense phases (Fig. 3A). Furthermore, to analyse backbone dynamics, ^15^N spin relaxation data were recorded. For free H1-CTD, the *R_1_* and *R_2_* relaxation rates display generally low and uniform values across the sequence, consistent with fast backbone dynamics (Fig. 3D). In contrast, diffusion-filtered relaxation data of H1-CTD in the dense phase show *R_1_* values comparable to those of the free protein, whereas *R_2_* values were elevated throughout the sequence, similar to the pattern observed for the CSPs (Fig. 3C). In contrast to ProTα, the more uniform distribution of positive charges along the H1-CTD sequence leaves no contiguous stretch of unperturbed residues.

### All-atom MD simulations recapitulate experimental dynamics and reveal both inter- and intramolecular contact patterns in the dense phase

To evaluate the residue-level data of the dense phase obtained from the NMR experiments within an atomistic representation of the condensate, we performed all-atom MD simulations of the condensate using Amber ff99SBws-LJ, a force field where charge interactions were optimized based on osmometry and other experimental data^37^. On the one hand, the NMR data provide a stringent test of the simulations, and on the other hand, the simulations can provide more detailed insights into the interactions and dynamics in the dilute and dense phases. We extracted the inter- and intrachain contacts. For intrachain contacts, we excluded the four nearest neighbours on each side in the sequence. We also calculated the *R_1_* and *R_2_* relaxation rates from the simulations (see Methods). Comparison of the experimentally measured relaxation rates of ProTα in the dense phase (ionic strength 33 mM) and in the ProTα:H1 heterodimer (163 mM) with corresponding relaxation rates computed from simulations of the dense phase (8 mM) and heterodimer (128 mM) revealed overall good agreement in the residue-specific relaxation profiles, although the *R*_2_ amplitude from simulation was larger than from experiment, suggesting nanosecond-timescale dynamics are slightly slower in the simulation (Fig. 4A). The simulated relaxation rates for monomeric ProTα were in overall good agreement with both the residue-specific profiles as well as overall amplitudes (Fig. S12A). This suggests that the slowed dynamics in the heterodimer and dense phase that give rise to elevated *R*_2_ values from the simulation relative to experiment arise from long-lived interactions in these species that are absent in monomeric ProTα. Note, however, that Amber ff99SBws-LJ^37^ still gives ProTα relaxation rates closer to experiment in both the heterodimer and the dense phase than the original ff99SBws force field (Fig. S12). A corresponding comparison for H1 was limited by the availability of experimental relaxation data only for ^15^N-H1-CTD. Despite this limitation, relaxation rates extracted from the simulations of the dense phase of ProTα:H1 show a uniform increase in the *R_2_* values compared with the heterodimer, representing the dilute phase, without indicating the appearance of specific interaction sites (Fig. S13). Notably, the overall profile recapitulates the experimental *R_2_* profile obtained for ^15^N-H1-CTD in the dense phase (Fig. S13).

**Figure 4.**
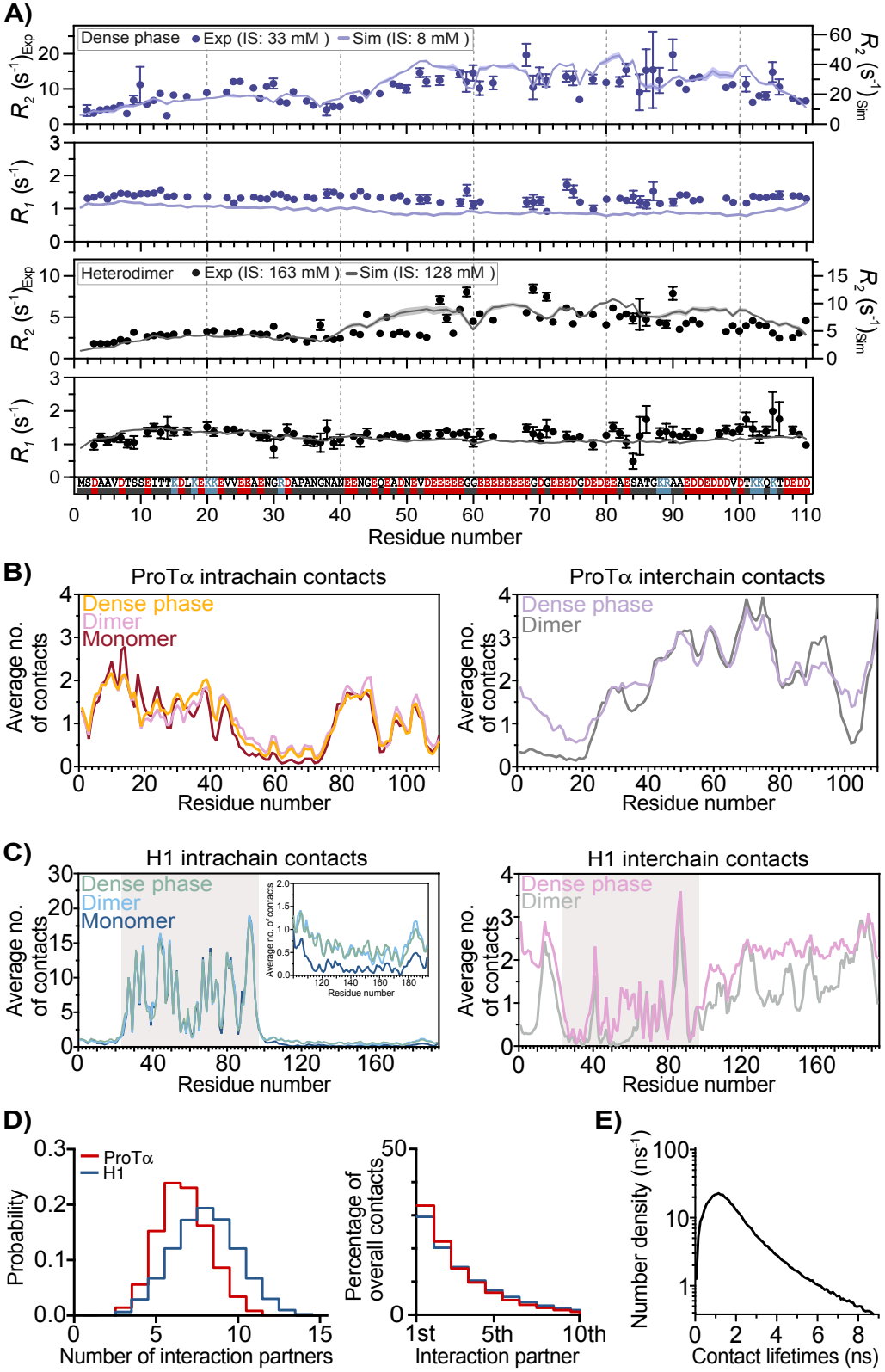
**All-atom MD simulations capture NMR experimental data and predict intra- and interchain contacts of ProTα and H1 in the dilute (heterodimer) and dense phases**. **A)** Comparison of experimentally determined R_2_ and R_1_ relaxation rates of ProTα in the heterodimeric complex with H1 (163 mM ionic strength) and in the dense phase with H1 (33 mM ionic strength), measured at 800 MHz, with corresponding relaxation rates obtained from simulations at ionic strengths of 128 mM and 8 mM, respectively. Errors from simulations are shown as shaded areas, while standard errors of the experimental fits are shown as error bars. **B)** Intrachain contacts of ProTα (left panel) for the monomer at 128 mM ionic strength, heterodimer with H1 at low ionic strength (10 mM), and in the dense phase with H1 at low ionic strength (8 mM). Interchain contacts of ProTα (right panel) with H1 in the heterodimer (10 mM) and with other chains in the dense phase (8 mM). **C)** Intrachain contacts of H1 (left) for the monomer at 128 mM ionic strength, heterodimer with ProTα at low ionic strength (10 mM), and in the dense phase with ProTα at low ionic strength (8 mM). A zoomed view of residues 100-193 with a different y-axis scale to improve visualization of intrachain contact differences. Interchain contacts of H1 with ProTα in the heterodimer (10 mM) and with other chains in the dense phase (8 mM) are shown on the right. Grey shaded region indicates the region corresponding to the globular domain of H1. **D)** Histograms (left panel) of the number of H1 molecules interacting with a single ProTα molecule (red) and of the number for ProTα molecules interacting with a single H1 molecule (blue). Histograms (right panel) of the contributions of each interaction partner to the total residue-residue contacts. All obtained at low ionic strength (8 mM). **E)** Distribution of contact lifetimes made by ProTα in the dense phase at low ionic strength (8 mM).

To relate these dynamic characteristics to molecular interactions, intra- and intermolecular contacts were extracted from the simulations. The intrachain contact profiles of both ProTα and H1 under dilute and dense phase conditions were similar in both magnitude and pattern (Fig. 4B, C). The monomeric states of both proteins displayed an overall slightly lower number of intrachain contacts in several regions (Fig. 4B, C). An analysis of interchain contacts revealed that ProTα shows similar contact profiles with H1 in the heterodimer and with other chains in the dense phase, except for the more sparsely charged N-terminal region, which forms few contacts with H1 in the heterodimer (Fig. 4B), consistent with previous reports^21^. The increased number of contacts observed in the N-terminal region of ProTα in the dense phase compared with the dilute phase is consistent with the experimentally observed elevated *R_2_* values in this region. For H1, the distribution of interchain contacts along the sequence is largely preserved between the heterodimer and the dense phase, indicating similar interaction regions in both phases (Fig. 4C), in accord with the similar chemical shift values of the two phases (Fig. 3A). However, the average number of interchain contacts formed by H1 is increased in the dense phase compared to the heterodimer, with the largest increase observed in the CTD (Fig. 4C).

Together, these intermolecular contacts result in an extensive interaction network between ProTα and H1 in the dense phase, with a protein mass fraction of 28% at 8 mM ionic strength and 23% at 128 mM ionic strength (Table S1), in which each ProTα molecule simultaneously interacts on average with approximately seven H1 molecules, while each H1 molecule interacts on average with approximately eight ProTα molecules (Fig. 4D). Despite this extensive network, individual contacts between residues are short-lived, with lifetimes in the low nanosecond range (Fig. 4E), supporting that the interaction network remains highly dynamic in the dense phase. In relation to the experimental relaxation data, these observations suggest that the increased average number of intermolecular contacts in the dense phase, particularly in the N-terminal region of ProTα and across the CTD sequence within full-length H1, may contribute to the elevated *R_2_* values and the associated changes in backbone dynamics.

### Quantifying counterion concentrations in dilute and dense phases and role in observed phase equilibrium

As the NMR data indicated that the protein concentration in the dilute phase of ProTα:H1 is higher than expected based on the previously reported phase diagram obtained from fluorescence spectroscopy^21^, the origin of this apparent discrepancy was explored. According to the phase diagram^21^, the proteins mixed within the two-phase regime separate into the dense and dilute phases, with the protein concentration of the latter being more sensitive to changes in the ionic strength than the former^21^. The phase diagram suggested that the dilute-phase protein concentration under the experimental conditions used by Galvanetto *et al.*^21^ would be in the nanomolar range at low salt concentrations, below the detection limit of NMR. However, the observation of signals from protein in the dilute phase in the NMR spectra implied that the actual protein concentration in the dilute phase must be higher in the NMR samples. Furthermore, measurements of the protein concentration in the dilute phase at increasing ProTα:H1 concentrations at charge balance suggest that, in addition to the ionic strength of the buffer, the total mixed protein concentration influences the protein concentration in the dilute phase. The protein concentration of the isolated dilute phase was quantified by absorbance measurements at 280 nm for samples containing 100-400 µM H1 mixed with ProTα at the corresponding charge balance ratio, with the KCl concentration kept constant (25 mM). We found an increase in dilute phase H1 concentration with total protein concentration (Fig. 5A), even though that at constant salt concentration the dilute phase concentration should be independent of the protein concentration, with only the fraction of dense phase varying^2^. This observed dependence of the dilute phase on total protein concentration suggests that protein-associated ions may contribute to the effective ionic strength of the solution, thereby modulating the phase equilibrium.

**Figure 5.**
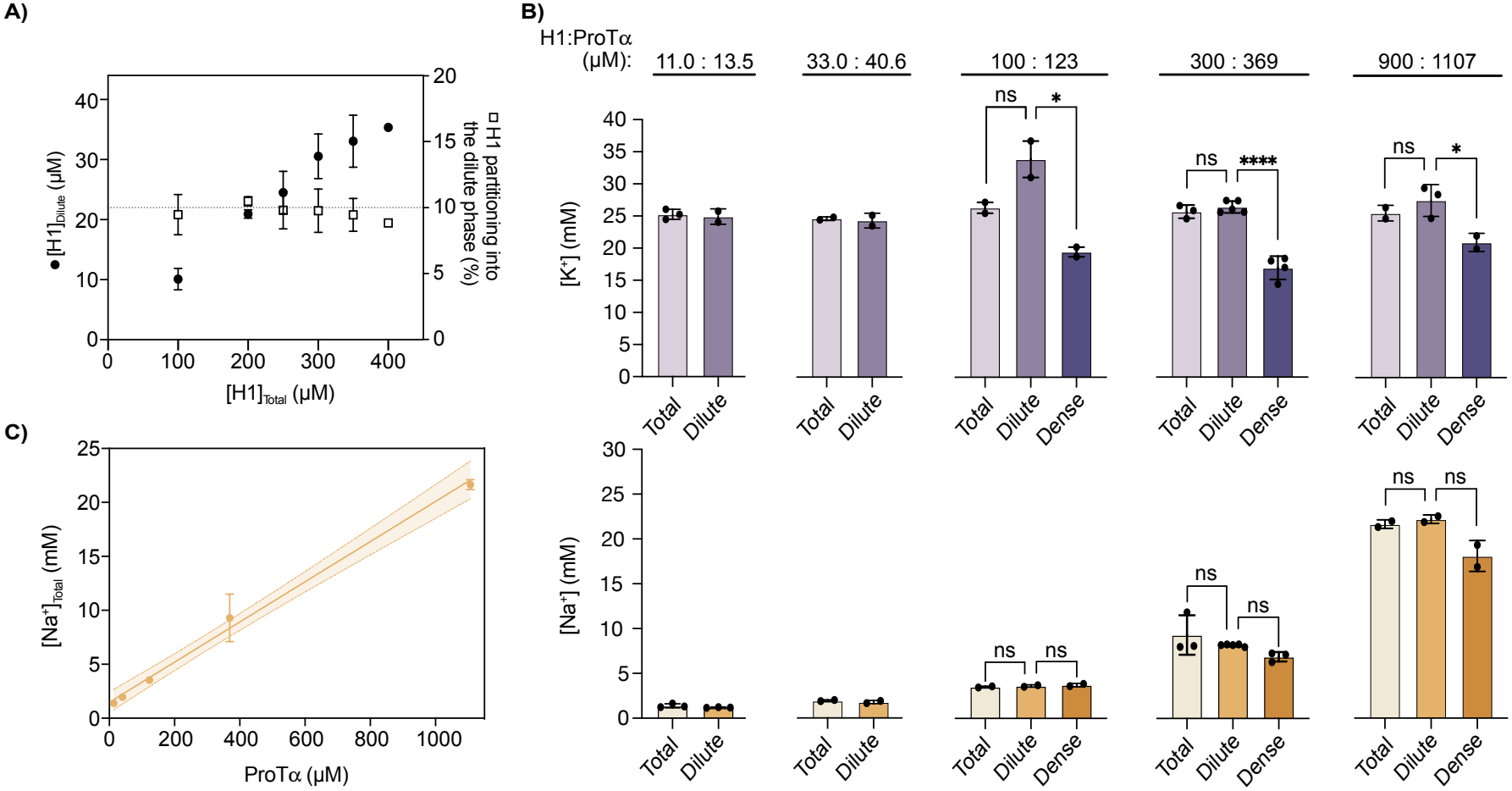
Na^+^ is associated with ProTα as counterions and K^+^ distributes differentially between the dilute and dense phases formed by H1: ProTα. **A)** Concentration of H1 in the dilute phase (closed circle, left axis), and the percentage of added H1 partitioning into the dilute phase (open circles, right axis) as a function of increasing H1 concentration mixed with ProTα at charge balance ratio. The H1 concentration in the dilute phase was determined by A_280 nm_. Data are presented as mean ± s.d. **B)** Bar plots of the ICP-MS measurements of K^+^ and Na^+^ concentrations on total, dilute phase, and dense phase samples at increasing protein concentrations of H1: ProTα mixed at charge balance ratio in TEK buffer with 25 mM KCl, pH 7.4. The concentration of mixed H1: ProTα (µM) is displayed at the top. The concentration of K^+^ and Na^+^ are shown as bar plots in purple and yellow colours, respectively. Error bars represent s.d. from 2-5 technical replicates. Statistical significance of ion concentration in the dense phase sample relative to dilute phase sample were assessed using a two-tailed t-tests based on the technical replicate measurements. ns = p>0.05, *=p≤0.05, ****=p≤0.0001. **C)** Concentration of Na^+^ in the total sample ([Na^+^]_Total_) measured by ICP-MS as a function of added ProTα concentration to H1 at charge balance ratio, fitted by linear regression (R^2^=0.9779; shaded area: 95% confidence interval). Data are presented as mean ± s.d.

To investigate a potential connection between protein concentration and ionic strength, we employed ICP-MS to quantify the concentrations of selected ions, specifically potassium (K^+^) and sodium (Na^+^) ions. The presence of K^+^ is expected to originate primarily from the buffer (25 mM KCl), whereas Na^+^ may be introduced by the buffers used during protein purification, and despite extensive dialysis against water, Na^+^ is retained as a counterion to ProTα. The concentrations of K^+^ and Na^+^ were quantified for protein mixtures with increasing total protein concentration, spanning H1 concentrations from 11 µM to 900 µM mixed with ProTα at charge balance. The lowest protein concentrations were similar to those used in previous single-molecule spectroscopy studies^21^, whereas the 300 µM H1 condition corresponds to the concentration employed for the NMR studies presented here. Using a positive displacement pipette, to ensure accurate volume transfer, ICP-MS measurements were performed for each condition on the total sample as well as on the isolated dilute and dense phases (when possible). As a control, we analysed the buffer, which was found to contain the expected concentration of K^+^ (25 mM) and only traces of Na^+^ (Fig. S14). With increasing protein concentration, ICP-MS revealed an increase in Na^+^ concentration, not observed for K^+^ (Fig. 5B). The increase in Na^+^ concentration with increasing total protein concentrations strongly suggests that the negatively charged ProTα is associated with Na^+^ counterions, most of which are expected to be released upon interaction with H1^33^. A linear correlation is observed between the total ProTα concentration and total Na^+^ concentration, with a slope of 0.019 mM [Na^+^]/µM ProTα, corresponding to ∼19 Na^+^ ions per ProTα molecule (Fig. 5C). Altogether, our data suggest that in complex coacervation involving highly charged proteins, protein-associated counterions can contribute to an increased ionic strength, helping to explain the higher dilute-phase protein concentration observed at the high protein concentrations relevant for NMR spectroscopy.

We also noted that the ion concentrations measured for the coexisting dilute and dense phases show a slight difference between the two phases. Specifically, the concentration of K^+^ is consistently lower in the dense phase. The Na^+^ concentration also appears slightly lower in the dense phase, but the difference is not statistically significant. These results are consistent with the ion density profiles from the MD simulations, which show lower K⁺ concentrations in the dense phase than in the dilute phase at both salt concentrations (Fig. S15). This trend is largely explained by the volume excluded by protein in the dense phase. At 128 mM KCl, scaling the dilute-phase K⁺ concentration by the ratio of dense- to dilute-phase water concentrations to account for this excluded volume effect, closely reproduces the simulated dense-phase K⁺ concentration. At 8 mM KCl, the dense-phase K⁺ concentration is slightly lower than predicted from the calculation using the water content (Table S1). At 8 mM KCl, the condition closer to the experimental ionic strength, Cl⁻ is enriched in the dense phase (∼14 mM), consistent with the slight excess of positive charge on the proteins in the simulated slab. At 128 mM KCl, both K⁺ and Cl⁻ concentrations are lower in the dense phase than in the dilute phase (Fig. S15). The difference in partitioning between the two ions is thus most pronounced at low salt, where the protein density is also higher (Table S1).

## Discussion

The structure and backbone dynamics of the charge-driven ProTα:H1 condensate were probed by NMR spectroscopy. Biphasic samples were prepared in low-percentage agarose, in which NMR signals from proteins in the dilute and dense phases were acquired simultaneously. While studies of macroscopic dense phase samples can provide valuable information, obtaining a homogeneous sample can be challenging due to the high viscosity and the large amounts of protein required. In addition, such samples may not capture effects associated with the droplet interface and the area-to-volume ratio relevant to micron-sized droplets^38^. Using the agarose approach, liquid droplets are captured within an agarose hydrogel, reducing nonspecific interactions with the NMR tube glass wall, droplet fusion and droplet sedimentation^30,32^. Especially sedimentation has been recognized as challenging for prolonged spectroscopic measurements of biphasic samples^39^. In addition, it has been argued that agarose hydrogels more closely mimic the cytoplasm and better preserve droplet morphology relevant to *in vivo* environments^30^.

Using this biphasic setup, we directly compared the dilute and dense phases and show that the translational diffusion of ProTα is reduced ∼45-fold in the dense phase relative to the dilute phase and the monomeric state (Fig. 2B). Despite the pronounced reduction in translational diffusion, proteins in the dense phase retain their structural disorder, as evidenced by the largely unchanged ^1^H-^15^N HSQC spectra (Fig. 1B, Fig, 3A). Consistently, the obtained SCS_Cα_ remain close to random coil values and show no indication of secondary structure induction in the dense phase (Fig. 1D). An overall preservation of structural disorder has been reported for a wide range of IDPs or IDRs engaging in condensates, including the N-terminal disordered region of Ddx4^40^, the intrinsically disordered domain of the nucleoprotein of measles virus (measles virus N_TAIL_)^41^, the hnRNPA2 low-complexity (LC) domain^42^, and the LC domain of Fused in Sarcoma (FUS)^43^. These systems generally undergo phase separation through homotypic interactions, and studies of these proteins indicate that they represent condensates formed through distinct driving forces. Ddx4 contains pronounced charge patterns and is rich in arginine and phenylalanine residues, while the measles virus N_TAIL_ is enriched in arginine residues, and like the heterotypic ProTα:H1 system, condensate formation is in both cases favoured by low ionic strength. In contrast, the LC domain of hnRNPA2 and FUS, also referred to as prion-like LC domains, are rich in polar and aromatic residues with only few aliphatic or charged residues, and their condensate formation is favoured by higher ionic strength. Despite these differences in sequence composition and the associated driving forces, all these systems share the common feature of remaining disordered within their condensate.

A pronounced difference in translational diffusion between the two phases permitted the use of diffusion-filtered NMR experiments to selectively probe residue-specific backbone dynamics within the dense phase of a biphasic sample. These measurements show a general decrease in the dynamics of the backbone across the protein sequence for both ProTα and H1-CTD (Fig. 2C, Fig. 3D). For ProTα in the dilute phase, which consists mainly of heterodimeric ProTα:H1, only the most acidic region is affected, reflected by elevated *R_2_* values in this segment. In the dense phase, additional residues within the less charged N-terminal region of ProTα are affected, suggesting that the dense phase promotes additional contacts along the ProTα chain that are not present in the heterodimer of the dilute phase. This interpretation is supported by interchain contact profiles obtained from all-atom MD simulations (Fig. 4B). The additional increase in *R_2_* values observed in the dense phase compared to the heterodimer may reflect the expanded conformation of the C-terminal segment of ProTα and its ability to engage simultaneously with several H1 molecules in the condensate environment, as suggested by single-molecule spectroscopy measurements and simulations^21,29^. In addition, the increased perturbation of the N-terminal region of ProTα in the dense phase is consistent with previous MD simulations indicating that interchain contacts in this region are more frequent and short-lived in the crowded environment of the dense phase, many of which were explained by non-attractive random collisions^21^. Although such non-attractive random collisions are very short-lived, the increased *R_2_* values suggest that their higher frequency can contribute to modulating backbone dynamics. Interestingly, a short uncharged segment of ProTα (Ala33-Asn40) retains its high mobility in the dense phase. This observation suggests that non-attractive random collisions in the crowded environment of the dense phase do not uniformly perturb the backbone dynamics along the chain but rather appear to be sequence-dependent, where some segments are remarkably isolated and remain highly dynamic, despite the increased frequency in non-attractive random collisions. Altogether, the residue-specific NMR spectroscopy data complement previous results on ProTα:H1 condensates obtained from single-molecule spectroscopy techniques and MD simulations, providing additional experimental insights into how extreme dynamics are encoded at the level of the protein backbone^21^. Importantly, the only moderate slowdown of the backbone dynamics in the complex coacervates and the agreement of the NMR relaxation rates with the atomistic MD simulations supports the absence of persistent salt bridges and the presence of dynamic shuffling of the interactions between side chains in the dense phase indicated by the simulations^21,29^. The NMR results further provide a stringent validation of the quality of the simulation force field^44^.

Although the concentration of ions can certainly vary between dense and dilute phases, this is an aspect that has received relatively little attention to date. Here, we have used ICP-MS data to separately probe the presence of counterions in dense and dilute phases (Fig. 5B-C). We observe differential ion partitioning between the dilute and dense phases of ProTα:H1 condensates, with K^+^ reduced in the dense phase in both experiment and simulation and Cl^-^ increased in the dense phase in simulations (Fig. 5B). The simulations can explain these effects almost quantitatively in terms of the volume excluded by the protein and the protein net charge, thus, water depletion and local protein charge largely explain ion partitioning, although residual exclusion remains at low salt. This suggests only small contributions from other types of preferential interactions between protein and ions. Beyond polyelectrolyte complex coacervation, differential ion partitioning has also been reported for several biomolecular condensate systems. Ausserwöger *et al*.^45^ showed that phase separation of full-length FUS, TDP43, and PGL3 induced at low ionic strength was accompanied by exclusion of ions from the condensate, consistent with our observations. On the other hand, phase separation of full-length FUS induced at higher ionic strength was associated with ion partitioning into the dense phase. These findings add to growing evidence showing that phase separation can reorganize not only proteins and nucleic acids but also the ionic microenvironment^45–48^.

Highly charged biopolymers, such as nucleic acids and highly charged IDPs are abundant in cells^27^. Biomolecular condensates formed by these components may be accompanied by ion release and differential ion partitioning, as observed here for the ProTα:H1 system *in vitro*. Differential ion partitioning may shape the local chemical environment within the cell, which in turn could play important roles in biological functions as well as their regulation^49^. Given that ProTα and H1 are both present in the nucleus and are involved in chromatin organization, the observations reported here raise the possibility that ion release, as well as the potential redistribution of ions via condensate formation during interactions between ProTα and H1, could influence the local chemical environment of chromatin, potentially affecting interactions between DNA and H1 and thereby contributing to chromatin remodeling.

### Materials and Methods Protein production

ProTα isoform 2 (UniProt P06454-2) was recombinantly expressed in *Escherichia coli* (*E. coli*) and purified as described^27^. For production of full-length linker histone H1.0 (H1) (Uniprot P07305) or the C-terminal domain of H1 (H1-CTD, residues 93-193), the coding sequences were inserted into a modified pET24a vector, encoding an N-terminal hexahistidine and SUMO-tag (His_6_-SUMO). The plasmids were transformed into *E. coli* BL21(-DE3) (New England Biolabs, Ipswich, USA) and expressed using Lysogeny Broth (LB) medium at 37°C, induced at an OD_600_ of 0.6-0.8 with 1 mM isopropyl-b-D-thiogalactopyranoside (IPTG) for 3 hours. For isotope-labelled proteins, the LB medium was replaced by M9 minimal media containing ^15^NH_4_Cl as the sole nitrogen source for uniformly ^15^N-labeling or combined with ^13^C-glucose as the sole carbon source if uniformly ^13^C, ^15^N labelling adding M2 trace solution (1 mL). Cell pellets were collected and resuspended in lysis buffer (150 mM NaCl, 25 mM Imidazole (Imi), 50 mM Tris-HCl, pH 8) supplemented with DNase I (10µg/ml), 2.5 mM MgCl_2_, 0.5 mM CaCl_2_, and lysed using a French pressure cell disrupter (Constant Systems LTd., Daventry, United Kingdom) at 20 kpsi. After clearing the lysate at 20,000xg for 45 min, the buffer of the supernatant was adjusted to higher salt to reach the final composition of buffer A (1M NaCl, 25 mM Imi, 50 mM Tris-HCl, pH 8), and subsequently passed twice over 5 mL Ni-NTA resin (Qiagen, Hilden, Germany), which was pre-equilibrated in buffer A. The resin was washed with 20 mL buffer A, and the protein subsequently eluted with buffer B (1M NaCl, 500 mM Imi, 50 mM Tris-HCl, pH 8) and stepped-wise dialysed into lower salt buffer C (400 mM NaCl, 20 mM Tris-HCl, pH 8). The protein was further purified using a HiTrap Heparin HP 1mL column (Cytiva, Marlborough, USA) and eluted in 20 mM Tris-HCl (pH 8) buffer with a gradient from 400 mM NaCl to 2M NaCl. Subsequently, samples supplemented with ∼0.1 mg His_6_-tagged ULP1-protease, purified as described^50^ for cleavage of His_6_-SUMO, were dialysed against buffer C (200 mM NaCl, 2mM DTT, 50 mM Tris-HCl, pH 8). Finally, the protein was purified by reversed-phase high-performance liquid chromatography (HPLC) with a Zorbax 300SB-C18 column (Agilent, Santa Clara, USA) column with a gradient from 0% (v/v) acetonitrile and 0.1% (v/v) trifluoroacetic acid in aqueous solution to 70% (v/v) acetonitrile. The fractions containing pure protein of interest were lyophilized and resuspended in water twice for protein concentration determination, and subsequently lyophilized into suitable aliquots and stored at -20°C.

### Turbidity measurements

Phase separation was quantified by measuring turbidity using a NanoDrop 1000 UV-Vis spectrophotometer (Thermo Scientific, Waltham, USA). The turbidity was assessed by the attenuation of light at 350 nm in accordance with an established protocol^21^. ProTα and H1 were mixed in a fixed final volume to yield a constant H1 concentration of 10 µM, while the ProTα concentration was varied to obtain different ProTα:H1 molar ratios. All samples were prepared in TEK buffer (25 mM KCl, 0.1 mM EDTA, 10 mM Tris-HCl, pH 7.4), and rapidly mixed for ∼10 sec before measurement. For each condition, two independently prepared samples were measured, and each sample in duplicate. The resulting attenuation values were normalized to the maximum light attenuation observed across all conditions.

### Protein concentration determination in the dilute phase

The concentration of full-length H1 in the dilute phase was determined for phase separated ProTα:H1 samples prepared at charge balance ratio over a range of protein concentrations, spanning form 100-400 µM H1 mixed with the corresponding charge balance concentration of ProTα. Samples were centrifuged at 20,000xg for 10 min to isolate the dilute phase. The H1 concentration in the dilute phase was quantified by absorbance at 280 nm using a NanoDrop 1000 UV-Vis spectrophotometer (Thermo Scientific, Waltham, USA). Measurements were performed in triplicates.

### NMR experiments

NMR experiments were acquired on a Bruker Avance III 750 MHz (^1^H) or on an Avance NEO 800 MHz (^1^H) spectrometers equipped with cryoprobes. Free induction decays were transformed and visualized using NMRpipe^51^ or Topspin version 4.0.7 and analysed using CcpNmr Analysis software version 2.5.2^52^. All NMR samples were prepared in a TEK buffer (0.1 mM EDTA, 10 mM Tris-HCl, pH 7.4, including specified concentrations of KCl), 10% (v/v) D_2_O, and 0.25 mM 4,4-dimethyl-4-silapentane-1-sulfonic acid (DSS) for referencing. All spectra were acquired at 293 K, unless otherwise stated. For samples containing ^15^N-H1-CTD, the pH was adjusted to pH 6.0 to minimize amide exchange using microliter addition of 0.1M HCl. NMR samples containing 0.4% (w/v) agarose were prepared using agarose (Carl Roth, Karlsruhe, Germany) soluble at ∼36 °C, following a published protocol^30^.

Assignments of backbone nuclei of ^13^C,^15^N-ProTα (375 µM) phase separated with H1 (305 µM) in TEK buffer with 25 mM KCl and 0.4% (w/v) agarose were performed manually from the analysis of ^1^H-^15^N-HSQC, 3D-HNCACB, 3D-HNCOCANNH, and 3D-HNCANNH spectra acquired with non-uniform sampling (deposited to Biological Magnetic Resonance Data Bank (BMRB) under accession ID: 54066). Assignment of backbone nuclei of ^13^C,^15^N-ProTα (150 µM) in TEK buffer with 25 mM KCl were similarly performed manually from the analysis of ^1^H-^15^N-HSQC, 3D-HNCACB, and 3D-HNCANNH spectra acquired with non-uniform sampling (deposited to BMRB under accession ID: 54065). The assignment of free ProTα in TEK with 155 mM KCl was obtained from previous work (BMRB ID: 27215)^27^ and used for guidance. Furthermore, backbone assignments of ^13^C,^15^N-H1-CTD (221 µM) were obtained in TEK buffer with 155 mM KCl, pH 6 at 283 K. Assignments were completed from manual analysis of ^1^H-^15^N-HSQC, 3D-HNCACB, 3D-HNCOCANNH, 3D-HNCANNH, 3D-HNCO, and 3D-HNCACO spectra acquired with non-uniform sampling (deposited to BMRB under accession ID: 54064). C_α_ secondary chemical shifts (SCS_Cα_) were calculated using the SBiNLab random coil reference set for IDPs^53^. ^1^H-^15^N HSQC spectra were acquired for ^15^N-ProTα alone (50 µM), as well as for biphasic and isolated dilute phase samples of ^15^N-ProTα:H1 (375 µM: 305 µM) and ^15^N-ProTα:H1-CTD (375 µM: 394 µM) in TEK buffer with 25 mM KCl. In addition, spectra were acquired for^15^N-ProTα:H1-CTD (50 µM: 52.5 µM) in TEK buffer with 155 mM KCl. NMR spectra under these conditions were recorded both in the absence and presence of 0.4% (w/v) agarose. Furthermore, ^1^H-^15^N HSQC spectra were acquired for 375 µM ^15^N-ProTα in TEK buffer with 25 mM KCl and 0.4% (w/v) agarose in the presence of varying concentrations of H1 (238-372 µM).

To investigate the effect of pH on the populations of the dense and dilute phases, ^1^H-^15^N-HSQC spectra were recorded for biphasic samples of ^15^N-ProTα:H1-CTD (210 µM: 220 µM) in TEK buffer with 25 mM KCl at pH 7.4 and pH 6.0. Additionally, ^1^H-^15^N-HSQC spectra were acquired for ^15^N-H1-CTD alone (200 µM) in TEK buffer, pH 6, with either 25 mM or 155 mM KCl at 293K and 283K, respectively. Spectra were also acquired for ^15^N-H1-CTD:ProTα (70 µM: 70 µM) in TEK buffer, pH 6, with 155 mM KCl, as well as for biphasic samples of ^15^N-H1CTD: ProTα (220 µM: 210 µM) in TEK buffer, pH 6, with 25 mM KCl and supplemented with 0.4% (w/v) agarose. ^1^H-^15^N HSQC spectra were acquired for full length H1 (278 µM) in TEK buffer with 155 mM KCl, pH 6 at 283K.

Amide CSPs were calculated from ^1^H-^15^N-HSQC spectra for ^15^N-H1-CTD alone and in the dense phase formed in the presence of ProTα, using equation (1)^54^:

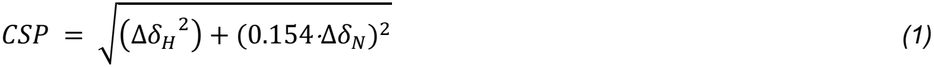

Translational diffusion of proteins in the dilute and dense phases was assessed by 3D-DOSY experiment using ledbpgphsqcsi3s3dpr.hk pulse sequence provided by Helena Kovacs (Bruker BioSpin, Switzerland) on a biphasic^15^N-ProTα:H1 sample (375 µM: 305 µM) in TEK buffer including 25 mM KCl, with gradient strength increasing linearly from 0.963 to 47.2 G/cm over 8 steps. The translational diffusion of 50 µM ^15^N-ProTα alone was assessed through a 1D-DOSY experiment with gradient strength increasing linearly from 0.963 to 47.2 G/cm over 32 steps. To determine the diffusion coefficients (*D*), the obtained decay profiles of selected peaks were plotted against the gradient strength and fitted to the Stejskal-Tanner derived equation (2):

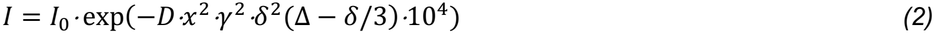

Where *I* is the intensity of the NMR signal at a given gradient strength, *I_0_* is the intensity without an applied gradient strength, *x* is the applied gradient strength in G/cm, *γ* is the gyromagnetic ratio of 26752 rad G*·*s^-1^, *δ* is the gradient pulse length set to 3 ms, and *Δ* is the diffusion delay set to 200 ms^55^. Furthermore, ZZ-exchange NMR experiments were recorded on a biphasic ^15^N-ProTα:H1 sample (375 µM: 305 µM) in TEK buffer including 25 mM KCl and 0.4% (w/v) agarose, using various mixing times (0.02, 0.1, 0.2, 0.4, 0.7 s).

Backbone dynamics were assessed through ^15^N spin relaxation experiments for determining *R_1_* and *R_2_* relaxation rates. These experiments were recorded at 800 MHz using the pulse sequences hsqct1etfgpsi3d and hsqct2etf3gpsi3d provided by the Bruker BioPack. For experiments on ^15^N-ProTα spectra were acquired using different relaxation delays of (20, 80, 200, 400, 600, 800, 1200, 1600) ms and (34, 68, 102, 136, 170, 204, 272, 340) ms for *R_1_* and *R_2_*, respectively, all recorded in triplicates of the same sample and in random order. For ^15^N-H1-CTD, spectra were acquired using different relaxation delays of (20, 80, 200, 400, 600, 800, 1200, 1600) ms and (0, 34, 68, 102, 136, 170, 204, 272) ms for *R_1_* and *R_2_*, respectively, all recorded in triplicates of the same sample and in random order. To obtain ^15^N spin relaxation data on the dense phase proteins in a biphasic sample, a diffusion filter was incorporated into the pulse sequence. This was achieved by replacing the initial ^1^H 90° excitation pulse in the experiment hsqct2etf3gpsi3d with a diffusion block (ledbpgp2s). The used pulse sequence and detailed parameters can be obtained on demand. The obtained peak intensity decays were fitted to a single exponential function to extract relaxation rates.

### Microscopy

Droplet formation was verified by differential interference contrast (DIC) microscopy on samples of either ProTα (375 µM) mixed with H1 (305 µM) or ProTα (375 µM) mixed with H1-CTD (394 µM) in TEK buffer including 25 mM KCl. For the former ProTα:H1 sample, images were also acquired in TEK buffer including 25 mM KCl in the presence of 0.4% (w/v) agarose. The DIC images were acquired on a Axio-Imager Z1 microscope (Carl Zeiss, Birkerød, Denmark) with a 40x-objective lens (Carl Zeiss, Birkerød, Denmark) and charge-coupled device (CCD) camera (Hamamatsu Photonics, town, Japan).

### ICP-MS

ICP-MS measurements were carried out on an inductively coupled plasma mass spectrometer (Agilent Technologies 8800 Triple Quadrupole ICP-MS (Agilent Technologies, Santa Clara, CA, USA) equipped with a cooled (5 ^◦^C) Scott-type spray chamber (Agilent Technologies, Santa Clara, CA, USA), a SeaSpray U-series concentric nebulizer (Glass Expansion, Weilburg, Germany), and a Agilent Technologies SPS4 autosampler. Measurements were performed on samples of phase separated ProTα:H1 spanning a range of protein concentrations (11-900 µM H1 mixed with ProTα at the corresponding charge balance ratios). Total samples were obtained directly from these mixtures, while the dilute phase and dense phase samples were obtained by centrifuging the sample at 20,000xg for 10 min. For samples containing H1:ProTα at 11 µM:13.5 µM and 33 µM: 40.6 µM, only dilute phase samples could be obtained. The total, dilute phase and dense phases samples were diluted 100-250 times in 69% (v/v) nitric acid and sonicated in a water bath for 10 min before incubated overnight. Next, the samples were further diluted 60 times in 1% (v/v) nitric acid. Standard curves for both Na^+^ and K^+^ were prepared from 1000 mg/L elemental standards (SPC Science, Quebec, Canada) of 5, 10, 25, 50, 100, 250 µg/L. All determinations were blank corrected using 1% nitric acid as blank solution. To verify method precision and accuracy and to monitor for instrumental drift, a standard reference 1640a (NIST, Gaithersburg, MD, USA) was measured at the beginning and end of each ICP-MS analysis sequence. The measured concentrations were within ± 10% of the certified values for potassium and sodium. In addition, blank samples and 25 µg/L standards for both cations (K^+^ and Na^+^) were measured every 14-18 samples. Raw data in counts per second (cps) were converted to concentrations (µg/L) using the standard curves and subsequently corrected for dilution to obtain concentrations of the given cation, Na^+^ or K^+^, present in the original samples.

### All-atom explicit-solvent molecular dynamics (MD) simulations

All-atom simulations of unbound ProTα, unbound full-length H1, ProTα-H1 heterodimers, and phase-separated ProTα-H1 slabs were performed using both Amber ff99SBws and Amber ff99SBws-LJ, following the simulation strategy described previously^21,29^. Both force fields use the TIP4P/2005s water model^56,57^ and Amber ff99SBws-LJ^37,58,59^ includes additional corrections to overly strong interactions between charged residues and between proteins and ions. All other simulation parameters were identical to previous work^21,29^. In short, the temperature was kept constant at 295.15 K using stochastic velocity rescaling^60^ (τ = 1 ps), and the pressure was kept at 1 bar with a Parrinello–Rahman barostat^61^. Long-range electrostatic interactions were computed using the particle-mesh Ewald method^62^ with a grid spacing of 0.12 nm. Dispersion interactions and short-range repulsion were described by a Lennard-Jones potential with a cutoff of 0.9 nm. Bonds involving hydrogen atoms were constrained to their equilibrium lengths using the LINCS algorithm^63^. Equations of motion were integrated with the leap-frog algorithm with a time step of 2 fs, with initial velocities drawn from a Maxwell-Boltzmann distribution at 295.15 K. Simulations were performed using GROMACS^64^, with versions 2019.4, 2020.3 and 2021.5 for Amber ff99SBws and version 2024.1 for Amber ff99SBws-LJ. We used the non-donor/acceptor-labelled variant of ProTa in all simulations. The simulation lengths and analyzed intervals are listed in Table S2. The Amber ff99SBws simulations of ProTα monomers, ProTα–H1 dimers and slabs followed the procedures described previously^21^. Monomers and dimers were simulated in truncated octahedral boxes. Slabs were simulated in rectangular boxes. Initial box dimensions are given in Table S2. For newly solvated systems, we energy-minimized the protein structures, solvated them with TIP4P/2005s water^56,57^, and minimized the solvated systems. We then replaced water molecules with K⁺ and Cl⁻ to reach the nominal salt concentration and neutralize the system, followed by a final energy minimization. For the Amber ff99SBws-LJ monomers, the 128 mM starting conformations matched those of the corresponding Amber ff99SBws monomers and were also used at 10 and 250 mM KCl. Amber ff99SBws-LJ dimers were started from snapshots at 1.00 µs of the corresponding Amber ff99SBws dimer trajectories^21^. The same four starting conformations were used at 10, 128 and 250 mM KCl. At 128 mM KCl, run 1 contained approximately 235,000 water molecules, 552 K⁺ and 562 Cl⁻. Additionally, we performed two independent Amber ff99SBws simulations of monomeric ProTα at 10 mM KCl (Table S2).

The starting structures and preparation of both Amber ff99SBws-LJ slabs were described previously^57^. The 128 mM slab was started from a snapshot at 4 µs of the Amber ff99SBws trajectory^21^. The 8 mM slab was started from a snapshot at 1.45 µs of the resulting Amber ff99SBws-LJ trajectory after removing equal numbers of K⁺ and Cl⁻ ions. Each slab contained 899,220 water molecules. The 8 mM slab contained 129 K⁺ and 241 Cl⁻ ions, and the 128 mM slab contained 2,418 K⁺ and 2,530 Cl⁻ ions. For these two slabs, the same trajectory intervals were used for calculating NMR observables and contact lifetimes (Table S2). For the density profiles, the final 3 µs of each interval were divided into three 1 µs blocks (3.80–6.80 µs at 8 mM and 2.50– 5.50 µs at 128 mM KCl).

To calculate the number of contacts made by each residue of ProTα and H1, we used a 1-nm cutoff between the C_α_ atoms of any two residues, as described previously^21^. For intrachain contacts, we excluded the four nearest neighbours on each side in the sequence. Contact profiles were averaged over four independent dimer simulations or over the 96 ProTα and 80 H1 chains in the dense phase. In all cases, error bars show one standard deviation.

NMR observables were calculated from all-atom simulations as described previously^29^. For each protein residue *i*, the trajectory of its backbone amide N-H vector 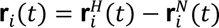 was first computed from the simulation trajectory saved at 10 ps intervals, where 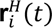 and 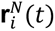 are, respectively, the positions of the amide hydrogen and nitrogen atoms. The correlation function

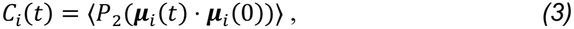

was calculated, where *P*_2_ is the second Legendre polynomial, 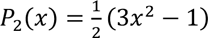, and *μ_i_* (*t*) = 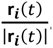. Relaxation rates were obtained from the spectral density of *C_i_*(*t*),

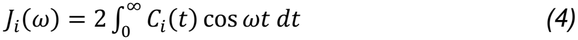

Second-rank orientational correlation functions were calculated for each residue and chain over all available time origins within the analyzed interval. Correlation functions were then averaged with equal weight over independent runs or over the 96 ProTα or 80 H1 chains in the dense phase before calculating relaxation rates.

In practice, a discrete Fourier transform of the correlation function was used in place of eq. 4 to evaluate the spectral density, truncated at a maximum lag of 40 ns for monomers and heterodimers and 500 ns for condensates. Simulation times were scaled by 0.94, the ratio of the TIP4P/2005s water self-diffusion coefficient at 22 °C to the experimental value at 20 °C, accounting for both the simulation–experiment temperature difference and errors in the water model’s diffusivity. Spectral densities were interpolated at the frequencies required below for a proton resonance frequency of 800 MHz. Relaxation rates *R*_1_ and *R*_2_ and steady-state NOEs, *h*, were given by:

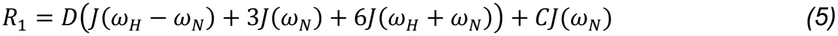

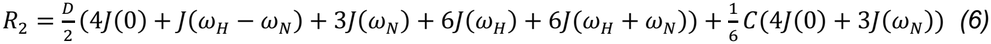

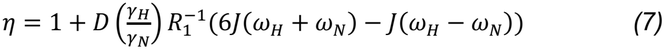

Where:

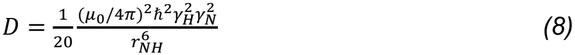

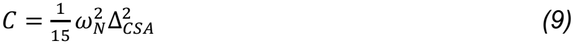

in which 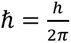 is Planck’s constant, *μ*_0_ is the vacuum magnetic permeability, *γ_H_*and *γ_N_* are the gyromagnetic ratios of ^1^H and ^15^N, respectively, *r_NH_* is the length of the amide N-H bond (0.1041 nm^65^), Δ_CSA_ is the chemical shift anisotropy (-170 ppm), and *ω_H_* and *ω_N_* are, respectively, the Larmor frequencies of the ^1^H and ^15^N nuclei at the magnetic field of interest.

For systems with independent simulations, we estimated the uncertainty in the relaxation rates by resampling whole trajectories with replacement. For systems with a single trajectory, we divided the analyzed interval into eight non-overlapping blocks for monomers or three for condensates and resampled these blocks with replacement. For condensates, we used the same time blocks for all chains and averaged the correlation functions over chains within each block. Each sample contained as many trajectories or blocks as the original set. For each residue, we averaged their correlation functions with equal weight and recalculated the relaxation rates. For sets of up to four trajectories or blocks, we included every possible sample with its probability of being drawn. For larger sets, we drew 200 random samples. We report the standard deviation of the resulting rates as the bootstrap standard error for each residue. For the Amber ff99SBws condensate at 8 mM KCl, the 1 µs analysis interval was too short to estimate this error at a lag of 500 ns.

Contact lifetimes were calculated as described previously^21,28^, using heavy-atom distance thresholds of 0.38 nm for contact formation and 0.80 nm for dissociation, with the periodic box of each trajectory frame. Only interchain ProTα –H1 and ProTα – ProTα contacts were included. The mean lifetime was the total bound time divided by the number of dissociation events. We calculated the mean lifetime separately for each non-overlapping 1 µs block (five blocks at 8 mM and four at 128 mM KCl) and report the sample standard deviation of the block means.

Mass, number and charge density profiles along the slab normal were calculated with the GROMACS *gmx density* tool every 200 ps within each 1 µs block. We counted one oxygen atom per water molecule to obtain the water number density. We used the mean profiles to identify the protein-rich slab interior and the protein-poor dilute region with stable water and ion densities (Table S2). The same boundaries, expressed as fractions of the box length along the slab normal, were used for all three blocks.

Concentrations were averaged over each dense or dilute region. The protein mass fraction was the protein mass divided by the total mass of protein, water and ions. To approximately account for the volume excluded by the protein, dense-phase values were multiplied by the dilute-to-dense water concentration ratio. For Cl⁻, we first subtracted the signed protein charge concentration in each region, calculated from all topology partial charges, including termini, and expressed in molar units. This accounts for the protein charge (+112 e in total, balanced by 112 additional Cl⁻ ions). All quantities and corrections were calculated separately for each 1 µs block and reported as the mean ± sample standard deviation across the three blocks (Table S2).

## DATA AVAILABILITY

Backbone NMR chemical shifts of H1-CTD (residues 93-193) and ProTα at low ionic strength and in biphasic sample with H1 have been deposited in the Biological Magnetic Resonance Data Bank (BMRB) under accession codes 54064, 54065, and 54066, respectively. CSPs, *R_1_* and *R_2_* values are collected in Supplementary data file 1. MD simulations are deposited at Xenodo.

## Acknowledgments

We thank S.A. Sjørup and J.H. Martinsen for skilled technical assistance.

## Funding

This work was made possible by grants from the Novo Nordisk Foundation Challenge grant REPIN (#NNF18OC0033926 to B.B.K. and B.S), by the Danish Research Councils (9040-00164B to B.B.K.), and by the Swiss National Science Foundation (10006187 to B.S.). We thank Villum Fonden for supporting the NMR infrastructure. NMR data were in part recorded at cOpenNMR funded by the Novo Nordisk Foundation (#NNF18OC0032996). R.B.B. was supported by the Intramural Research Program of the National Institute of Diabetes and Digestive and Kidney Diseases (NIDDK) within the National Institutes of Health (NIH). The contributions of the NIH author are considered Works of the United States Government. The findings and conclusions presented in this paper are those of the authors and do not necessarily reflect the views of the NIH or the U.S. Department of Health and Human Services. We used the computational resources of Piz Daint, Alps, and Eiger at the CSCS Swiss National Supercomputing Center, and of the National Institutes of Health HPC Biowulf cluster (http://hpc.nih.gov).

## Author Contributions

F.S.B, N.G., B.S. and B.B.K. conceived the study with input from A.P; F.S.B performed and analysed the NMR experiments, turbidity measurements, and protein concentration determination of dilute phase protein. A.P. designed the pulse sequence for the diffusion filtered NMR experiments. Diffusion NMR and the diffusion filtered NMR experiments were performed by F.S.B with assistance from A.P. The simulations were performed and analysed by M.T.I and R.B. F.S.B prepared the samples for ion concentration determination by ICP-MS and performed and analysed the samples by ICP-MS with assistance from S.S. F.S.B. generated all figures. F.S.B, M.T.I, N.G., R.B.B., B.S. and B.B.K. discussed the data, and F.S.B. and B.B.K. wrote the paper with input from all authors. R.B.B., B.S., and B.B.K. supervised the work.

## Competing Interest Statement

The authors declare no competing interest.

## Classification

Biological Sciences, Physical Sciences

## Notes

### Competing Interest Statement

The authors have declared no competing interest.

