## Supplementary Figures and Tables for "Phase Separation of Two Highly Charged Disordered Proteins Resolved at the Residue Level"

[1]REPIN, [2]Structural Biology and NMR Laboratory, The Linderstrøm-Lang Centre for Protein Science, Department of Biology, University of Copenhagen, Denmark, [3]Department of Biochemistry, University of Zurich, Zurich, Switzerland, [4]Department of Physics, University of Zurich, Zurich, Switzerland. [5]CNRS, CEA, University of Grenoble Alpes, Institut de Biologie Structurale, Grenoble, France. [6]Department of Pharmacy, University of Copenhagen, Denmark. [7]Laboratory of Chemical Physics, National Institute of Diabetes and Digestive and Kidney Diseases, National Institutes of Health, Bethesda, MD, USA.


#### SUPPLEMENTARY FIGURES


**Fig. S1:** Phase separation is most pronounced at charge balance ratio.

**Fig. S2:** $^{1}H$-$^{15}N$ HSQC NMR measurements of droplet-sedimented $^{15}N$-ProT$\alpha$:H1 biphasic sample.

**Fig. S3:** Comparison of structure and dynamics of free ProT$\alpha$ and ProT$\alpha$:H1-CTD complex in the absence and presence of agarose.

**Fig. S4:** Variation in ProT$\alpha$:H1 molar ratio modulates phase partitioning and chemical shifts**.**

**Fig. S5:** Diffusion measurements on ProT$\alpha$ in the dilute phase, dense phase, and alone.

**Fig. S6:** Exchange behavior between dilute and dense phases enables selective NMR measurements of the dense phase.

**Fig. S7:** Backbone dynamics of ProT$\alpha$ in complex with H1 under non-phase separating conditions.

**Fig. S8:** Spectral overlay of biphasic sample at pH 7.4 and 6.0.

**Fig. S9:** Spectral overlay of full-length H1 and H1 CTD.

**Fig. S10:** Assignment of H1-CTD.

**Fig. S11:** Spectral overlay of free H1-CTD and H1-CTD in the dense phase.

**Fig. S12**: Comparison of experimental and simulated $^{15}N$-spin relaxation rates at varying ionic strengths using the Amber ff99SBws and Amber ff99SBws-LJ force fields

**Fig. S13.** Comparison of experimentally determined $^{15}N$-spin relaxation rates of H1-CTD with rates extracted from all-atom MD simulation.

**Fig. S14:** ICP-MS measurements of $K^+$ and $Na^+$ concentration in TEK buffer with 25 mM KCl.

**Fig. S15:** Dense and dilute phase composition from simulations.

**Table S1**: KCl partitioning and phase composition in optimized-force-field slabs.

**Table S2**: Simulation trajectories and NMR analysis intervals.

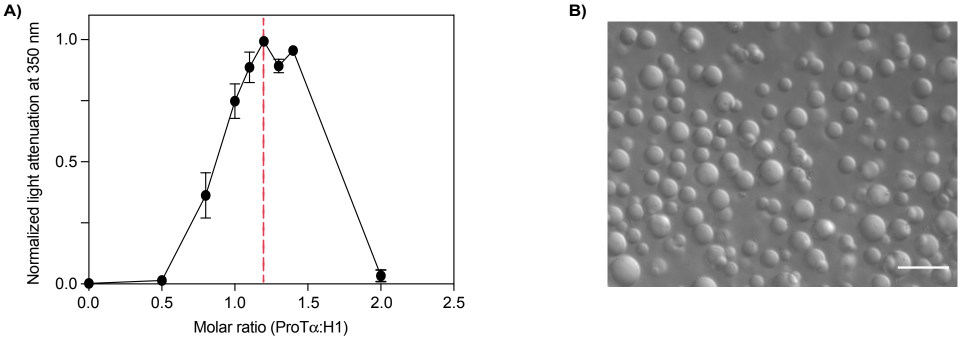


**Fig. S1. Phase separation is most pronounced at charge balance ratio. A)** Droplet formation was assessed by measuring the relative turbidity, quantified as the attenuation of light at 350 nm, for fixed concentrations of H1 (10 µM) and varying concentrations of ProTα (0-20 µM) in in TEK buffer containing 25 mM KCl, 0.1 mM EDTA, 10 mM Tris-HCl, pH 7.4. Dashed red vertical line indicates the charge balance molar ratio of ProTα:H1. **B)** DIC microscopy image of ProTα and H1-CTD mixed at charge balance ratio (1:1.05) in TEK buffer containing 25 mM KCl, 0.1 mM EDTA, 10 mM Tris, pH 7.4. Scalebar: 20 µm.

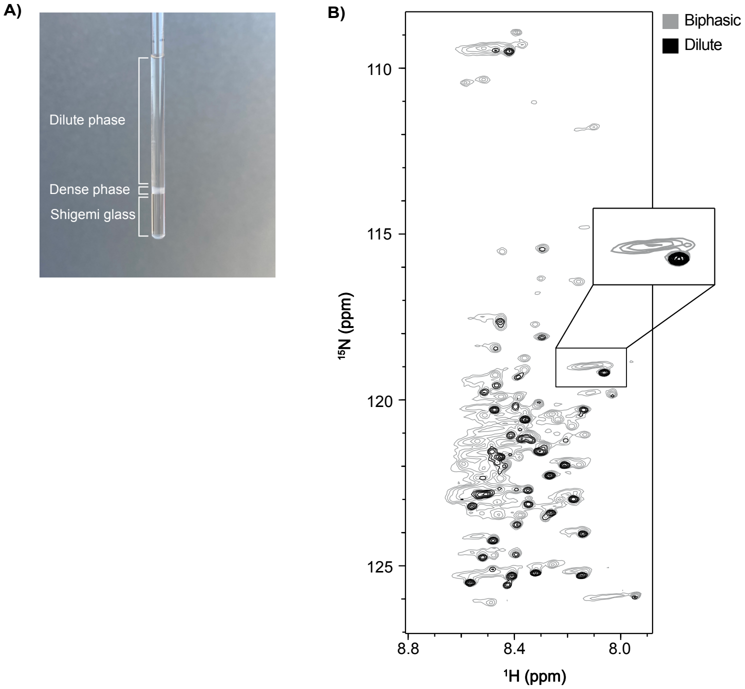


**Fig. S2. $^1H$-$^{15}N$ HSQC NMR measurements of droplet-sedimented $^{15}N$-ProTα:H1 biphasic sample. A)** An NMR sample of phase separated $^{15}N$-ProTα:H1 with sedimented droplets in a 3 mm Shigemi tube. **B)** $^1H$-$^{15}N$ HSQC spectra of the biphasic sample corresponding to panel A (grey), and the corresponding isolated dilute phase sample (black).

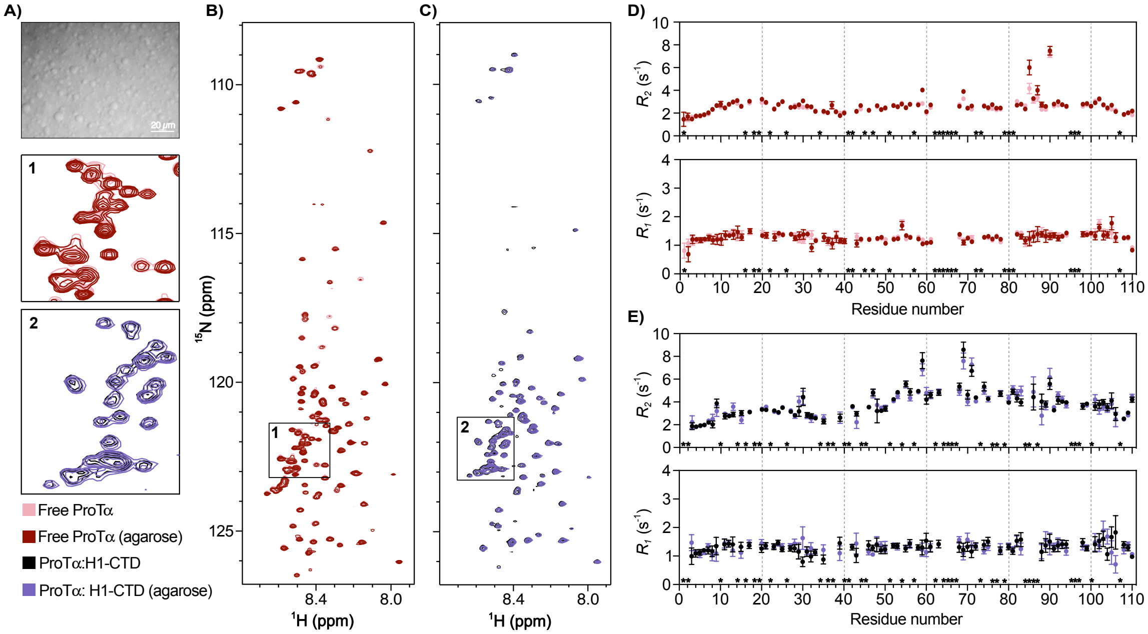


**Fig. S3. Comparison of structure and dynamics of free ProTα and ProTα:H1-CTD complex in the absence and presence of agarose. A)** Differential interference contrast (DIC) microscopy image of ProTα and H1-CTD mixed at charge balance ratio in buffer containing 0.4% (w/v) agarose, 25 mM KCl, 0.1 mM EDTA, 10 mM Tris, pH 7.4. Scalebar corresponds to 20 µm. **B)** $^{1}H$-$^{15}N$ HSQC spectra of $^{15}N$-ProTα alone in the absence (light pink) and in the presence of 0.4% (w/v) agarose (deep pink) with zoom region 1. **C)** $^{1}H$-$^{15}N$ HSQC spectra of $^{15}N$-ProTα:H1-CTD under non-phase separating conditions (163 mM ionic strength) in the absence (black) and in the presence of 0.4% (w/v) agarose (purple) with zoom region 2. **D)** $R_2$ (top) and $R_1$ (bottom) $^{15}N$-relaxation rates of $^{15}N$-ProTα (50 µM) in the absence and presence of 0.4% (w/v) agarose**. E)** $R_2$ (top) and $R_1$ (bottom) $^{15}N$-relaxation rates of $^{15}N$-ProTα:H1-CTD (50 µM:52.5 µM) in the absence and presence of 0.4% (w/v) agarose. For D)-E), data were recorded at 800 MHz. Error bars are standard errors of the fit to the experimental data. Black asterisks indicate prolines, unassigned residues, or overlapping peaks and/or insufficient data quality in one or more datasets.

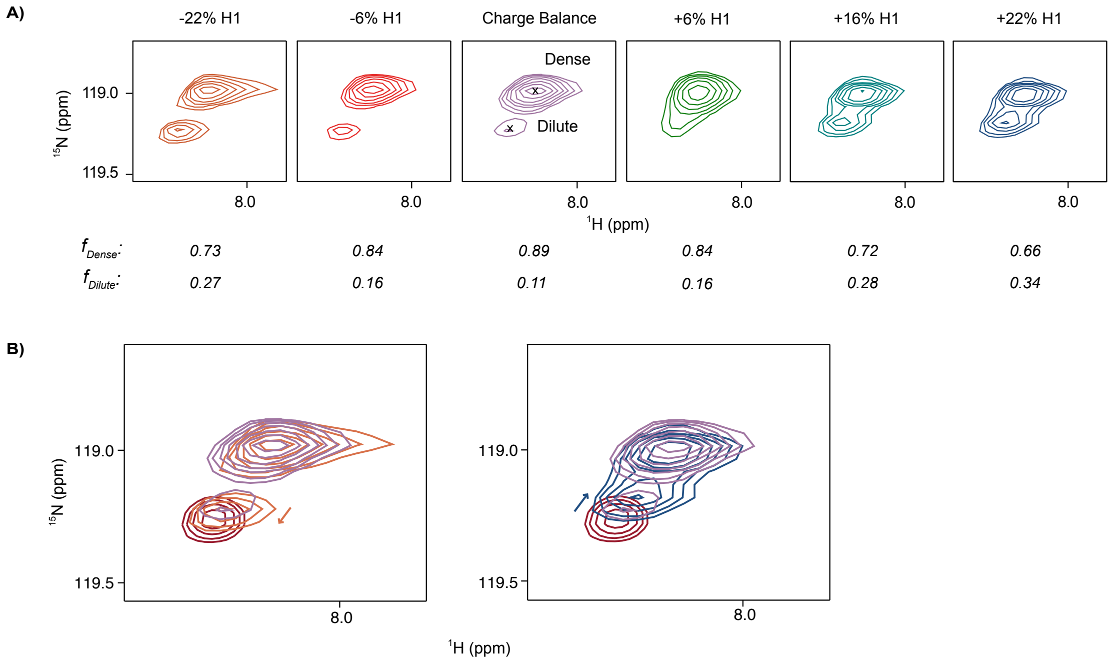


**Fig. S4. Variation in ProTα:H1 molar ratio modulates phase partitioning and chemical shifts.** **A)** $^{1}H$-$^{15}N$ HSQC spectra showing a zoom region of the dilute and dense phase peaks of Val6 in biphasic $^{15}N$-ProTα:H1 samples. Spectra were recorded at fixed concentration of ProTα (375 μM) and varying H1 concentrations (238 – 372 μM). The charge balance ratio and the percentage deviation of H1 from charge balance are indicated at the top. The estimated volume fraction of the dilute phase ($f_{dilute}$) and dense phase ($f_{dense}$) Val6 peaks are noted below for each condition. **B)** $^{1}H$-$^{15}N$ HSQC spectra corresponding to panel A, showing overlaid spectra of biphasic $^{15}N$-ProTα:H1 at charge balance ratio (pink), free ProTα (red) and samples with either -22% (orange) or +22% H1 (blue) relative to charge balance ratio, shown in the left and right panels, respectively. The arrows indicate the position of the dilute phase peak relative to the dilute phase peak at charge balance ratio.

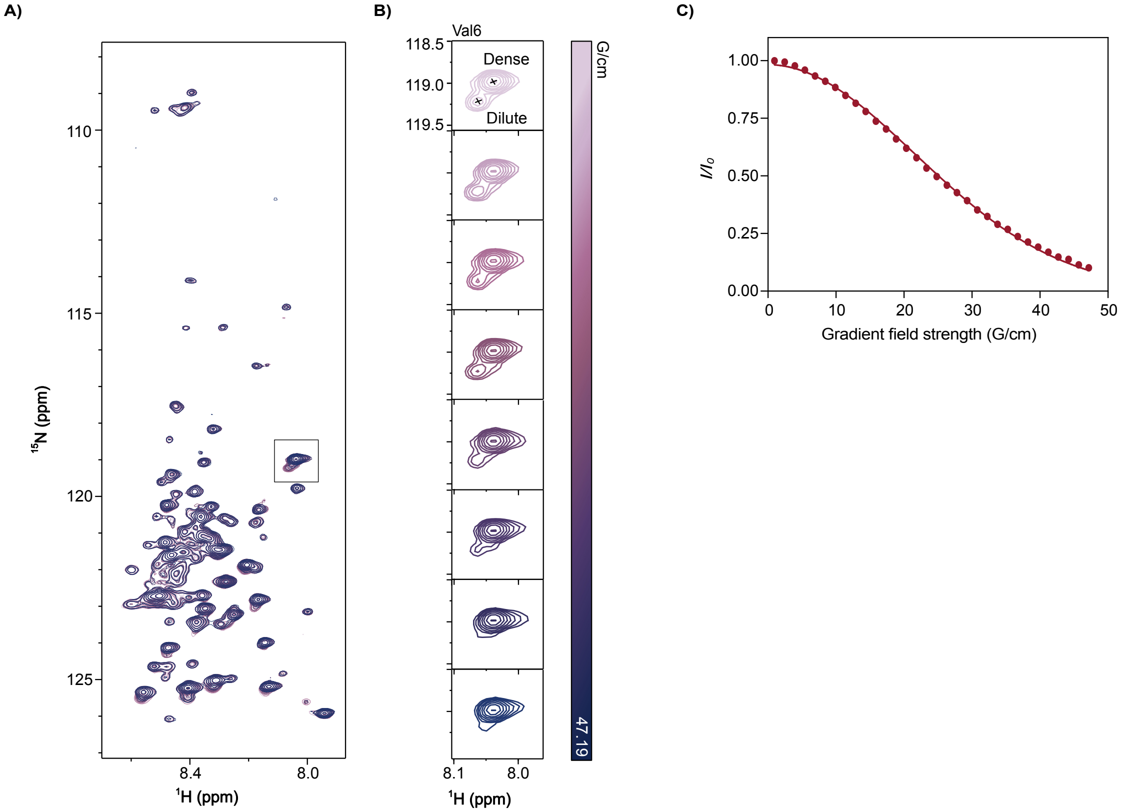


**Fig. S5. Diffusion measurements on ProTα in the dilute phase, dense phase, and alone. A)** pseudo-3D DOSY $^{1}H$-$^{15}N$ HSQC spectra recorded on a $^{15}N$-ProTα:H1 biphasic sample. **B)** zoomed region, corresponding to the marked region in panel A of Val6 with dilute phase and dense phase peaks marked. The region is shown for increasing gradient strength vertically as indicated by the color gradient from light pink (low strength) to dark purple (high strength). **C)** 1D DOSY of ProTα alone (50 μM) in TEK buffer with 25 mM KCl recorded with a diffusion delay of 200 ms and a gradient pulse length of 3 ms. Data points are fitted to the Stejskal-Tanner equation[1].

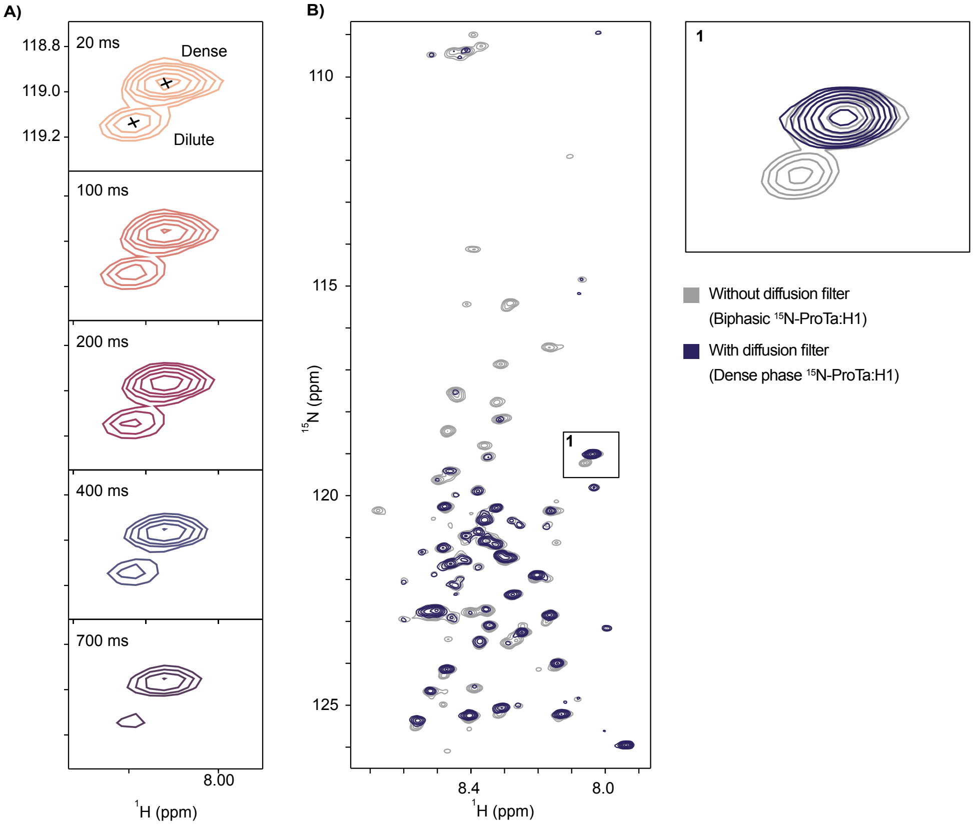


**Fig. S6. Exchange behavior between dilute and dense phases enables selective NMR measurements of the dense phase. A)** ZZ exchange NMR experiment on phase separated $^{15}N$-ProT$\alpha$:H1, showing a zoom-in region containing the dilute phase and dense phase peaks of Val6 at varying mixing times (indicated in the top left corner of each spectrum). **B)** $^{1}H$-$^{15}N$ HSQC spectra of a biphasic $^{15}N$-ProT$\alpha$:H1 sample obtained without (grey) and with (blue) a diffusion filter, highlighting the dense phase signals. A zoom region (region 1) is shown.

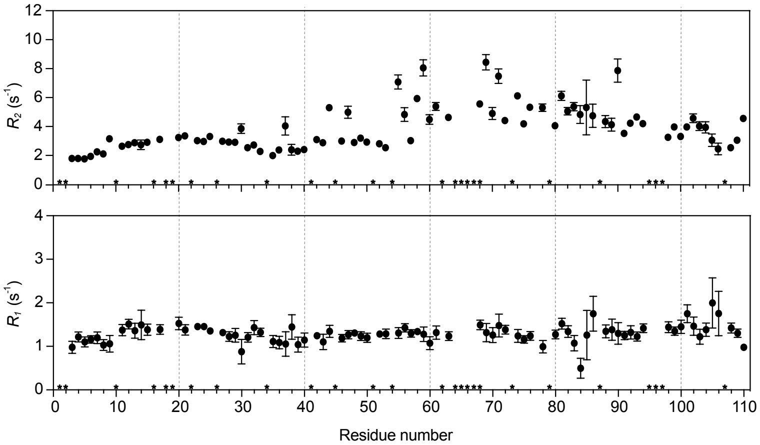


**Fig. S7. Backbone dynamics of ProT$\alpha$ in complex with H1 under non-phase separating**

**conditions.** $R_2$ (top) and $R_1$ (bottom) $^{15}N$ spin relaxation experiments recorded on $^{15}N$-ProTα:H1 (50μM:41μM) in TEK buffer with 155 mM KCl. Black asterisks indicate prolines, unassigned residues, or overlapping peaks and/or insufficient data quality.

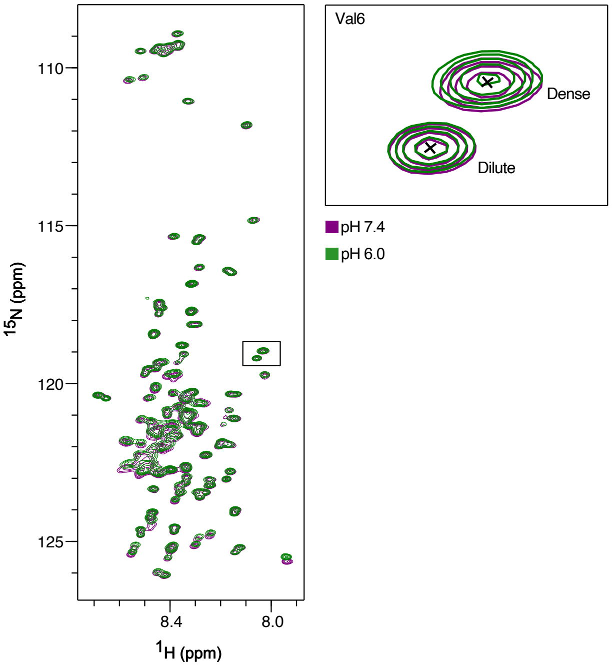


**Fig. S8. Spectral overlay of biphasic sample at pH 7.4 and 6.0.** $^{1}H$-$^{15}N$ HSQC spectra of biphasic $^{15}N$-ProTα:H1-CTD in TEK with 25 mM KCl, 0.4% (w/v) agarose at pH 7.4 (purple) and pH 6.0 (green), showing zoomed-in region on Val6 dilute and dense phase peaks, showing comparable dilute and dense phase peaks obtained at pH 7.4 and pH 6.

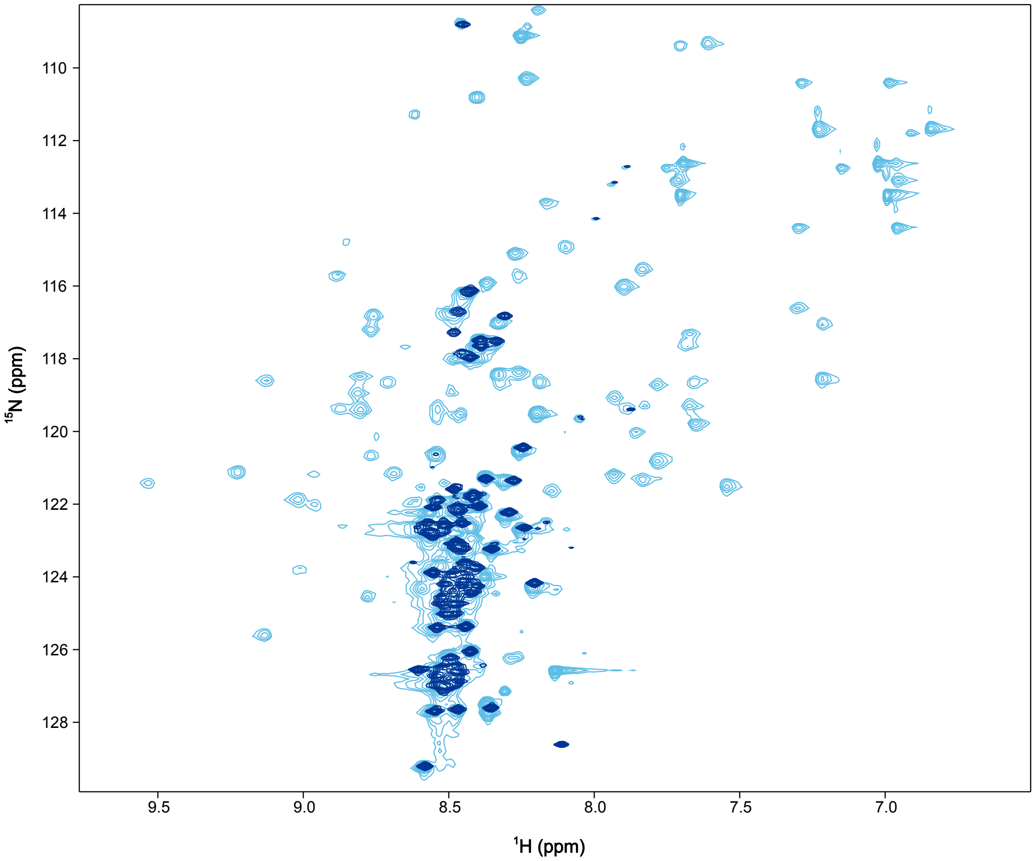


**Fig. S9. Spectral overlay of full-length H1 and H1 CTD.** $^{1}H$-$^{15}N$ HSQC spectra of free full-length H1 (light blue) and free H1-CTD (dark blue) in TEK with 155 mM KCl at 10 °C. The majority of the H1-CTD amide peaks overlay the narrowly dispersed peaks from H1, indicating structural similarity of the H1-CTD alone and within full-length H1. Dispersed peaks originate from the folded $GD^2$.

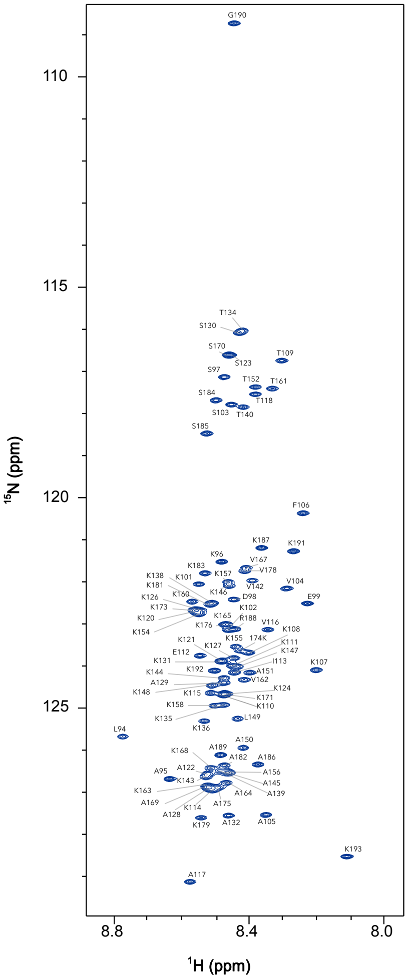


**Fig. S10. Assignment of H1-CTD.** $^{1}H$-$^{15}N$ HSQC spectrum of $^{13}C$,$^{15}N$-H1-CTD (221 µM) in TEK buffer with 155 mM KCl, pH 6 at 10 °C, with assigned peaks labelled by residue.

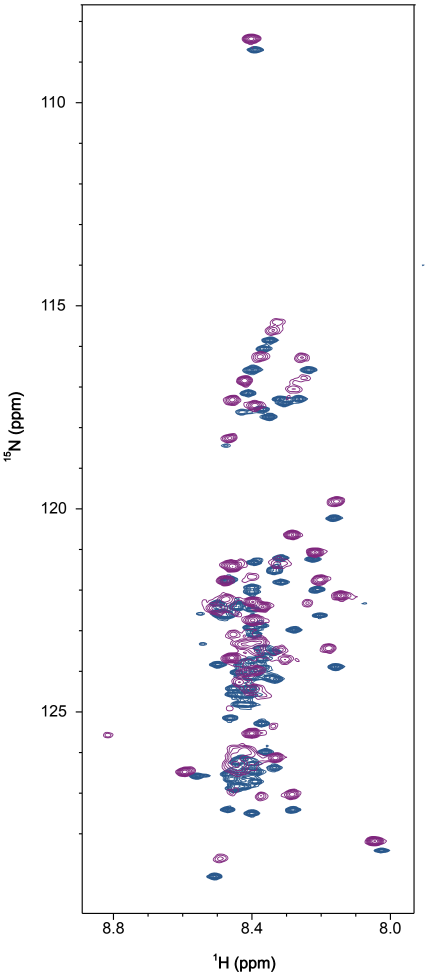


**Fig. S11. Spectral overlay of free H1-CTD and H1-CTD in the dense phase.** $^{1}H$-$^{15}N$ HSQC spectra of 200 µM $^{15}N$-H1-CTD alone (blue) and of H1-CTD in the dense phase with ProTα (purple), obtained by applying a diffusion filter on the biphasic sample containing 221 µM $^{15}N$-H1-CTD and 210 µM ProTα. All samples were prepared in TEK buffer with 0.4% (w/v) agarose, 25 mM KCl, pH 6.

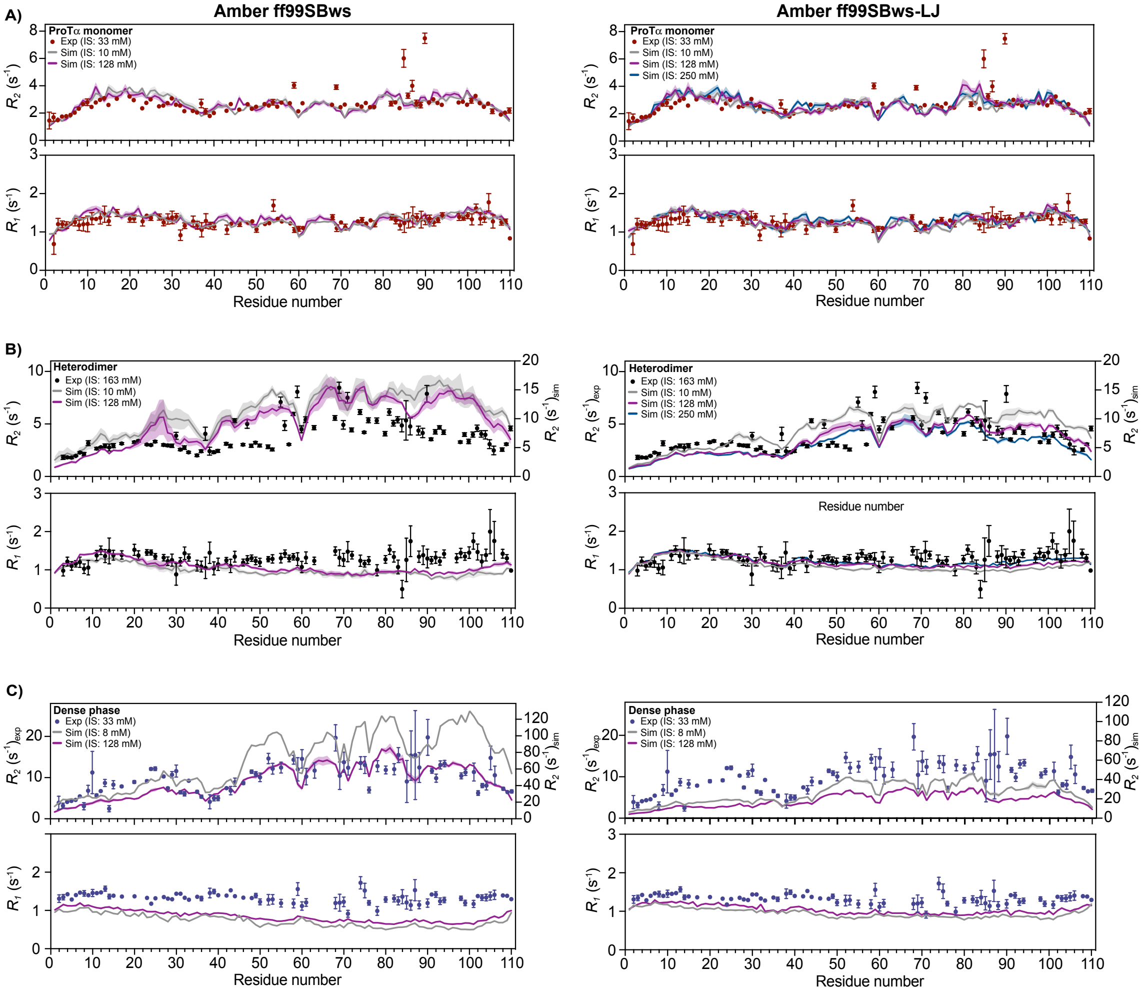


**Fig. S12. Comparison of experimental and simulated $^{15}N$-spin relaxation rates at varying ionic strengths using the Amber ff99SBws and Amber ff99SBws-LJ force fields. A)** Comparison of experimentally determined $R_2$ and $R_1$ $^{15}N$-spin relaxation rates for monomeric ProTα at 33 mM ionic strength with relaxation rates obtained from simulations at varying ionic strengths (see color key) using the Amber ff99SBws (left) and Amber ff99SBws-LJ (right) force fields. **B)** Comparison of experimentally determined $R_2$ and $R_1$ $^{15}N$-spin relaxation rates for ProTα in the heterodimer with H1 at 163 mM ionic strength, with relaxation rates obtained from simulations at varying ionic strengths (see color key) using the Amber ff99SBws (left) and Amber ff99SBws-LJ (right) force fields[3,4]. **C)** Comparison of experimentally determined $R_2$ and $R_1$ $^{15}N$-spin relaxation rates for ProTα in the dense phase at 33 mM ionic strength with relaxation rates obtained from simulations at varying ionic strengths (see color key) using the Amber ff99SBws (left) and Amber ff99SBws-LJ (right) force fields.

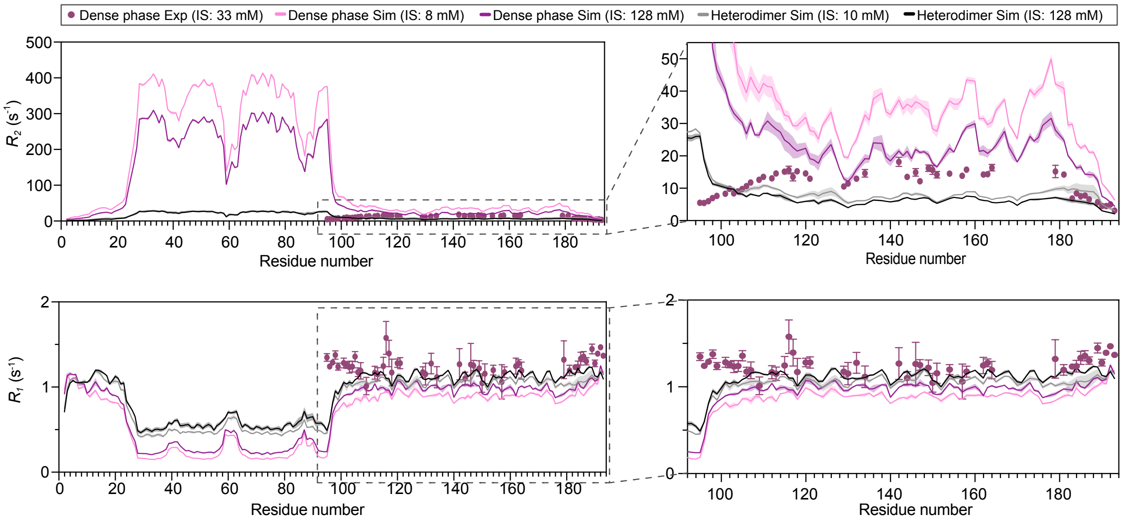



**Fig. S13. Comparison of experimentally determined $^{15}N$-spin relaxation rates of H1-CTD with rates extracted from all-atom MD simulation.** Simulated $R_2$ and $R_1$ relaxation rates for H1 in the dense phase at 8 mM and 128 mM ionic strengths and in the heterodimer at 10 mM and 128 mM ionic strengths is displayed in comparison to experimentally determined relaxation rates of H1-CTD in the dense phase at 33 mM ionic strength (see color key). Note that the N-terminal tail of the H1-CTD begins at residue 93 of full-length H1, and zoomed-in view of this region is shown on the right. Errors from simulations are shown as shaded areas, while standard errors of the fit to the experimental data are shown as error bars.

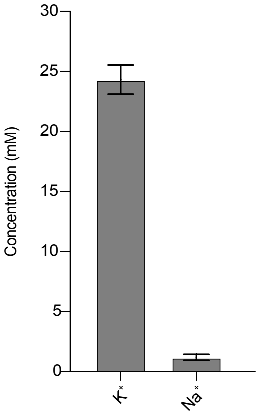



**Fig. S14. ICP-MS measurements of $K^+$ and $Na^+$ concentration in TEK buffer with 25 mM KCl.**

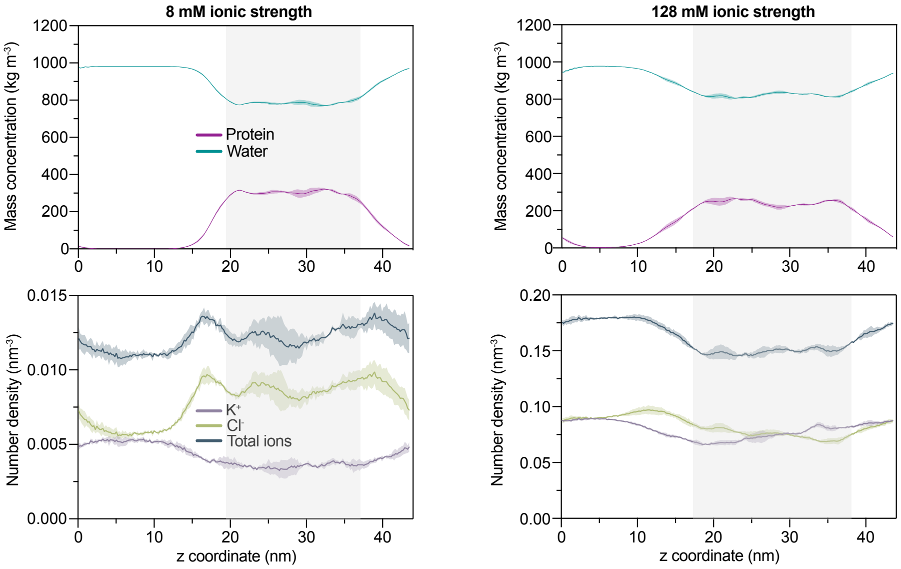


**Fig. S15. Dense and dilute phase composition from simulations.** Mass concentration of protein and water (top), and the ion number density of $K^+$, $Cl^-$, and total ions (bottom). Simulations were performed at low ionic strength (8 mM; left) and at higher ionic strength (128 mM; right). Uncertainties from the simulations are shown as shaded areas. The regions marked in the shaded grey band (19.23 nm < z < 37.07 nm and 17.26 nm < z < 38.08 nm for 8 mM and 128 mM ionic strength, respectively) correspond to the dense phase.

**Table S1. KCl partitioning and phase composition in optimized-force-field slabs**

Ion concentrations and phase composition in the dense and dilute regions of the slabs. Values are means ± sample standard deviations across three 1 μs blocks. Dashes indicate quantities reported only for the dense phase.

| Quantity | 8 mM KCl Dense | 8 mM KCl Dilute | 128 mM KCl Dense | 128 mM KCl Dilute |
|---|---|---|---|---|
| z region [nm] | 19.23–37.07 | 3.96–9.91 | 17.26–38.08 | 2.98–8.13 |
| $K^+$ concentration [mM] | 5.9 ± 0.3 | 8.7 ± 0.3 | 123.3 ± 0.8 | 147.2 ± 0.6 |
| Total $Cl^-$ concentration [mM] | 14.4 ± 0.6 | 9.5 ± 0.3 | 125.1 ± 0.9 | 150.5 ± 0.6 |
| $Cl^-$ after charge correction [mM] | 6.0 ± 0.1 | 9.5 ± 0.3 | 123.5 ± 0.8 | 147.7 ± 0.5 |
| Protein mass concentration [mg $mL^{-1}$] | 301 ± 2 | 0.008 ± 0.005 | 242 ± 2 | 4 ± 1 |
| Water concentration ratio (dense/dilute) | 0.800 ± 0.002 | — | 0.8419 ± 0.0009 | — |
| Protein mass fraction [%] | 27.7 ± 0.2 | — | 22.6 ± 0.1 | — |
| Water depletion [%] | 20.0 ± 0.2 | — | 15.81 ± 0.09 | — |
| $K^+$ after excluded volume correction [mM] | 7.4 ± 0.4 | — | 146.5 ± 0.8 | — |
| $Cl^-$ after charge and excluded volume corrections [mM] | 7.5 ± 0.2 | — | 146.7 ± 0.7 | — |

Profiles cover 3.80–6.80 μs at 8 mM and 2.50–5.50 μs at 128 mM KCl. Densities were calculated every 200 ps. $Cl^-$ after charge correction is the total $Cl^-$ concentration minus the signed protein charge concentration in the same region, calculated from topology partial charges and expressed in molar units. Water correction multiplies dense-phase $K^+$ and charge-corrected $Cl^-$ concentrations by the dilute-to-dense water concentration ratio.

### Table S2. Simulation trajectories and NMR analysis intervals.

KCl concentration, number of independent runs, initial box dimensions, simulation length per run and interval used for NMR analysis.

#### Amber ff99SBws-LJ

| System | KCl (mM) | Independent runs | Box size (nm) | Length per run (µs) | Analyzed interval (µs) |
| --- | --- | --- | --- | --- | --- |
| H1 monomer | 10 | 1 | 23 | 3.59 | 0.02–3.59 |
| H1 monomer | 128 | 1 | 23 | 5.11 | 0.02–5.11 |
| H1 monomer | 250 | 1 | 23 | 3.62 | 0.02–3.62 |
| ProTα monomer | 10 | 1 | 20 | 4.02 | 0.02–4.02 |
| ProTα monomer | 128 | 1 | 20 | 3.43 | 0.10–3.43 |
| ProTα monomer | 250 | 1 | 20 | 3.97 | 0.02–3.97 |
| ProTα–H1 dimer | 10 | 4 | 21 | 10.03–10.04 | 0.02 to end |
| ProTα–H1 dimer | 128 | 4 | 21 | 10.03–10.10 | 0.02 to end |
| ProTα–H1 dimer | 250 | 4 | 21 | 10.04–10.08 | 0.02 to end |
| ProTα–H1 slab | 8 | 1 | 26.5 × 26.5 × 43.6 | 6.80 | 1.80–6.80 |
| ProTα–H1 slab | 128 | 1 | 26.5 × 26.5 × 43.7 | 5.50 | 1.50–5.50 |

#### Amber ff99SBws

| System | KCl (mM) | Independent runs | Box size (nm) | Length per run (µs) | Analyzed interval (µs) |
| --- | --- | --- | --- | --- | --- |
| H1 monomer | 128 | 1 | 23 | 3.50 | 0.02–3.50 |
| ProTα monomer | 10 | 2 | 18 | 2.43–2.52 | 0.02 to end |
| ProTα monomer | 128 | 1 | 20 | 3.19 | 0.00–3.19 |
| ProTα–H1 dimer | 10 | 4 | 21 | 1.80 | 0.02 to end |
| ProTα–H1 dimer | 128 | 6 | 21 | 2.13–3.16 | Runs 1–4: 0.30 to end<br>Runs 5–6: 0.10 to end |
| ProTα–H1 slab | 8 | 1 | 26.5 × 26.5 × 43.6 | 1.10 | 0.10–1.10 |
| ProTα–H1 slab | 128 | 1 | 26.7 × 26.7 × 44.0 | 6.02 | 1.50–6.02 |
